# UniPerturb: a unified end-to-end pipeline for reproducible analysis of consortium-scale single-cell CRISPR screen datasets

**DOI:** 10.64898/2026.12.08.772420

**Authors:** Lucas Ferreira da Silva, Logan Blaine, Alejandro Barrera, Olga Pushkarev, Mpathi Nzima, Evelin Jiang, Ian Whaling, Adam Klie, Sara Geraghty, Yanyan Alexandra Mo, Timothy Barry, Eric Che, Ruhi Rai, Boxun Li, Tri C. Nguyen, Weizhou Qian, Andreas Roman Gschwind, Gary Yang, Sidharth Raghavan, Lei Wang, Huan Zhao, Thomas Cowart, Basheer Becerra, Chong Y. Park, Chikara Takeuchi, A. Sina Booeshaghi, Nan Zhang, Jiahui (Hazel) Zhao, Nan Hu, Daniel E. Bauer, Richard Sherwood, Guillaume Lettre, S. Stephen Yi, Ben Hitz, Eugene Katsevich, Danwei Huangfu, Charles A. Gersbach, Gary Hon, Jesse M. Engreitz, Luca Pinello

**Affiliations:** Molecular Pathology Unit, Krantz Family Center for Cancer Research, Massachusetts General Hospital, Charlestown, MA, USA; Department of Pathology, Harvard Medical School, Boston, MA, USA; Department of Biomedical Informatics, Harvard Medical School, Boston, MA, USA; Department of Biomedical Engineering, Center for Advanced Genomic Technologies, Duke University, Durham, NC, USA; Department of Genetics, Stanford University, Stanford, CA, USA; Basic Science and Engineering (BASE) Initiative, Betty Irene Moore Children’s Heart Center, Lucile Packard Children’s Hospital, Palo Alto, CA, USA; Stanford Cardiovascular Institute, Stanford University, Stanford, CA, USA; Department of Obstetrics and Gynecology, Cecil H. and Ida Green Center for Reproductive Biology Sciences, UT Southwestern Medical Center, Dallas, TX, USA; Department of Cellular and Molecular Medicine, University of California San Diego, La Jolla, CA, USA; Division of Hematology/Oncology, Boston Children’s Hospital, Boston, MA, USA; Department of Statistics and Data Science, The Wharton School, University of Pennsylvania, Philadelphia, PA, USA; Gilbert S. Omenn Department of Computational Medicine & Bioinformatics, University of Michigan, Ann Arbor, MI, USA; Department of Biomedical Engineering and McKusick-Nathans Department of Genetic Medicine, Johns Hopkins University, Baltimore, MD, USA; Department of Neurosurgery and Dan L Duncan Comprehensive Cancer Center, Baylor College of Medicine, Houston, TX, USA; Department of Computing and Mathematical Sciences, California Institute of Technology, Pasadena, CA, USA; Molecular and Cell Biology, University of California Berkeley, Berkeley, CA, USA; Developmental Biology Program, Memorial Sloan Kettering Cancer Center, New York, NY, USA; Division of Genetics, Department of Medicine, Brigham and Women’s Hospital and Harvard Medical School, Boston, MA, USA; Montreal Heart Institute, 5000 Bélanger Street, Montréal, Québec, H1T 1C8, Canada; Department of Medicine, Université de Montréal, 2900 Boul. Édouard-Montpetit, Montréal, Québec, H3T 1J4, Canada; The Novo Nordisk Foundation Center for Genomic Mechanisms of Disease, Broad Institute of MIT and Harvard, Cambridge, MA, USA; Gene Regulation Observatory, Broad Institute of MIT and Harvard, Cambridge, MA, USA; Department of Biostatistics, Harvard T.H. Chan School of Public Health, Boston, MA, USA

## Abstract

Single-cell CRISPR screens link genetic perturbations to transcriptome-wide responses and are widely used to map gene regulatory networks, interpret genetic variants and identify therapeutic targets. However, differences in experimental protocols, guide library designs, sequencing chemistries and analysis tools make datasets from different laboratories difficult to compare or integrate. Here we present UniPerturb, a modular Nextflow pipeline that takes single-cell CRISPR screens from sequencing reads to perturbation effects. UniPerturb combines standardized metadata, which describe read structures, guides and analysis settings, with a shared MuData format that records each step of the analysis, and it runs on local machines, computing clusters and cloud platforms. Assay-specific recipes adapt the workflow to enhancer mapping, targeted transcript profiling, large-scale gene repression and base editing, and allow comparison with published effect estimates. To test robustness across technologies, four laboratories of the Impact of Genomic Variation on Function (IGVF) Consortium profiled aliquots of WTC11 induced pluripotent stem cells from two biological replicates transduced with the same CRISPRi library targeting transcriptional regulators, using three commercial droplet-based chemistries and the open-source CC-Perturb-seq protocol. After uniform processing with UniPerturb, the four datasets agreed in guide recovery, in on-target repression (72–84% of intended targets detected) and in transcriptome-wide responses, which matched known targets of regulators. UniPerturb provides validated workflows, metadata standards and documented examples that make the analysis of single-cell CRISPR screens reproducible and comparable across assays, technologies and laboratories.

## Introduction

Genome-scale perturbation screens use RNA interference, CRISPR–Cas9 knockout, base editing, and CRISPR interference or activation to test the functions of thousands of variants, elements or genes in parallel (Boutros *et al*., 2004; Gilbert *et al*., 2014; Shalem *et al*., 2014). In pooled screens with a predefined readout, changes in guide abundance can identify perturbations that affect survival, proliferation or a phenotype selected by cell sorting (Gilbert *et al*., 2014; Shalem *et al*., 2014). Such measurements can leave the underlying transcriptional response and differences between cell states unresolved.

Perturb-seq combines pooled CRISPR screening with single-cell RNA sequencing to link perturbation identity and gene expression in the same cell (Adamson *et al*., 2016; Dixit *et al*., 2016). A whole-transcriptome readout can capture changes at the target gene and across the wider transcriptional program, as well as variation among cells carrying the same perturbation. These measurements have been used to dissect the unfolded protein response, map candidate enhancers to nearby genes and assign functions to poorly characterized genes at genome scale (Adamson *et al*., 2016; Gasperini *et al*., 2019; Replogle *et al*., 2022). Single-cell CRISPR screens have thus emerged as a powerful strategy for mapping gene regulatory networks, interpreting genetic variants and identifying therapeutic targets across diverse biological systems.

Several variants of Perturb-seq exist. For example, Targeted Perturb-seq (TAP-seq) selectively amplifies a defined set of transcripts, increasing sensitivity for genes included in the panel (Schraivogel *et al*., 2020). Split-pool barcoding provides a way to scale single-cell profiling, and combinatorial indexing has enabled perturbation screens across multiple cell lines and conditions (Rosenberg *et al*., 2018; Jiang *et al*., 2025). Sample barcodes preserve sample identity when libraries are pooled (McGinnis *et al*., 2019). Finally, dual-guide designs allow genetic interactions to be tested by comparing single and combined perturbations, and pooled base editing can link individual nucleotide changes to transcriptional effects (Norman *et al*., 2019; Replogle *et al*., 2020; Morris *et al*., 2023).

These assay choices determine which reads carry cellular barcodes and guide identities, which transcripts are measured and which perturbation–gene pairs can be tested. For example, 3′ and 5′ direct-capture libraries place guide information in different read structures (Replogle *et al*., 2020). Several tools have been developed to address different parts of the required analysis from raw sequencing reads to inference of perturbation effects. Commonly used tools include Cell Ranger and kallisto-bustools for read processing and counting (Replogle *et al*., 2020; Melsted *et al*., 2021; Sullivan *et al*., 2025), CLEANSER for modeling ambient guide RNA during guide assignment, and SCEPTRE and PerTurbo (github.com/pinellolab/perturbo) for testing associations between perturbations and gene expression (Barry *et al*., 2021; Liu *et al*., 2025). Broader frameworks exist for neighboring problems, such as nf-core/crisprseq (nf-co.re/crisprseq) for pooled screens read out by guide abundance in bulk DNA and Pertpy for downstream analysis of single-cell perturbation data (Heumos *et al*., 2026), but they do not take a single-cell CRISPR screen from sequencing reads to perturbation effects. Each laboratory therefore assembles its own combination of tools, and the proliferation of experimental protocols, library designs, sequencing chemistries and analysis tools has created a fragmented landscape in which datasets from different laboratories are difficult to compare or integrate.

Connecting these steps across assays is not trivial and requires a record of how libraries were interpreted, how cells and guides were filtered and which tests were run. For example, SeqSpec provides a machine-readable description of sequencing library structure, and scPerturb illustrates how harmonized annotations and quality control can support comparisons across published datasets (Booeshaghi, Chen and Pachter, 2024; Peidli *et al*., 2024). Differences in experimental design also affect the choice and calibration of statistical tests, as shown for screens at low multiplicity of infection (Barry *et al*., 2024). In the absence of standardized computational infrastructure and quality-control metrics, meaningful cross-dataset analyses remain difficult. Reproducible analysis therefore requires both shared data specifications and a workflow that records the assay-specific settings used at each stage.

Here we present UniPerturb, a modular end-to-end pipeline for consortium-scale single-cell CRISPR screens. UniPerturb uses Nextflow to orchestrate read processing, quality control, guide assignment and perturbation-effect inference (Di Tommaso *et al*., 2017). These steps run as configurable yet standardized modules, with deployment options from local execution to high-performance computing clusters and cloud platforms. Library metadata describes read structures and perturbations, and run configurations record analytical settings. MuData stores linked measurements and guide assignments (Bredikhin, Kats and Stegle, 2022). Standardized output tables report perturbation effects at guide and targeted-element resolution. We also provide assay-specific recipes for enhancer mapping, targeted transcript profiling, essential-scale gene perturbation and base editing, and demonstrate their utility on public datasets. Finally, four IGVF laboratories profiled aliquots of WTC11 induced pluripotent stem cells (iPSCs) using different single-cell technologies. The cells came from two biological replicates transduced with the same CRISPRi library. We show that UniPerturb is robust to these technological differences, recovering consistent guide assignments, element-level perturbation effects and downstream transcriptional programs across all four datasets. The shared responses recover the known targets and direction of effect of regulators such as REST, HIF1A and the PRC2 members EZH2 and SUZ12, which indicates that this agreement reflects biology and not only technical concordance. By providing validated workflows, metadata standards, documented examples and recipes for enhancer, gene and variant perturbations, UniPerturb makes standardized analysis accessible to the broader community as single-cell CRISPR screening scales toward genome-wide applications.

## Results

### UniPerturb analyzes diverse single-cell CRISPR screens in one end-to-end workflow

We developed UniPerturb to process single-cell CRISPR screens with different read structures and guide-capture designs in one Nextflow workflow (**Fig. 1a**). The samplesheet links sequencing batches and replicates to paired FASTQ files and records the measured modalities (RNA, guides and, when present, hashtag oligonucleotides (HTOs)) and barcode inclusion lists. SeqSpec describes the read structure, the guide metadata table identifies the perturbations, and the run configuration records the analysis settings. UniPerturb checks the input specifications, quantifies RNA and guide molecules with kallisto-bustools, applies quality-control filters, assigns guides to cells and tests perturbation effects. In hashed experiments, the workflow also quantifies HTOs and uses them to demultiplex samples. We designed UniPerturb as a modular pipeline in which each stage adds its results to a shared MuData object. This object acts as a running record of the analysis, accumulating counts, QC annotations, guide assignments and perturbation-effect estimates as the data move from quantification to inference, so that every result can be traced back to the cells and guides that produced it. Alongside the MuData files, UniPerturb outputs QC summaries, local and global effect tables at guide and targeted-element resolution, and a dashboard for reviewing the run.

**Figure 1.**
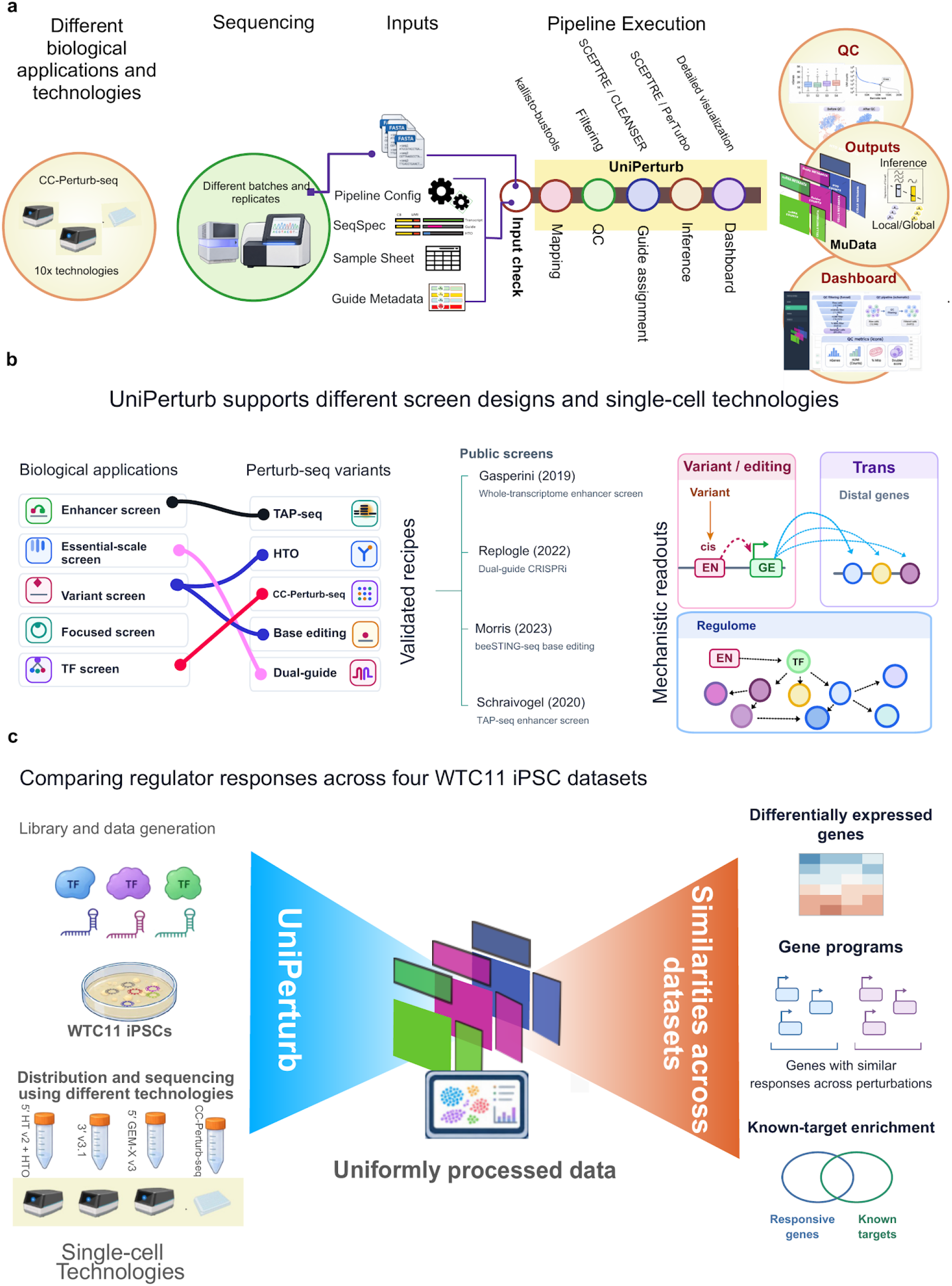
UniPerturb workflow and applications across single-cell CRISPR screens. **a**, Overview of the UniPerturb Nextflow pipeline. Libraries from diverse single-cell CRISPR assays (e.g., 10x Genomics, CC-Perturb-seq) across sequencing batches and replicates are linked via four structured inputs (pipeline configuration, SeqSpec, samplesheet, and guide metadata). The workflow executes modular stages (input checking, read mapping with kallisto-bustools, quality-control filtering, guide assignment with SCEPTRE or CLEANSER, and local/global perturbation inference with SCEPTRE and PerTurbo) to produce a unified MuData object, QC and inference summaries, and an interactive execution dashboard. **b**, Modularity across biological applications and Perturb-seq variants. UniPerturb supports validated analysis recipes (Gasperini et al., 2019; Replogle et al., 2022; Morris et al., 2023; Schraivogel et al., 2020) connecting biological applications (enhancer, essential-scale, variant, focused, and transcription factor screens) with assay designs (TAP-seq, HTO, CC-Perturb-seq, base editing, and dual-guide screens) to generate mechanistic readouts, including *cis* regulatory links, *trans* effects on distal genes, and regulatory networks (regulome). **c**, Cross-technology benchmarking in the IGVF interlaboratory evaluation. Aliquots of WTC11 iPSCs transduced with the same CRISPRi library targeting transcriptional regulators were profiled across four laboratories using distinct single-cell technologies (10x 5′ HT v2 + HTO, CC-Perturb-seq, 10x 3′ v3.1 and 10x 5′ GEM-X v3) and uniformly processed with UniPerturb to compare differentially expressed genes, gene programs and enrichment of known regulatory targets across datasets.

Single-cell CRISPR assays can address different biological questions, and the assay design determines the analysis recipe (**Fig. 1b**). For example, in an enhancer screen with targeted Perturb-seq (TAP-seq), the measured transcript panel defines which enhancer–gene links can be tested. In a large-scale dual-guide screen, the two guides that target the same gene can be grouped to estimate their combined effect on the perturbation-level expression profile.

To evaluate how UniPerturb handles different combinations of applications and technologies, we built recipes for four public screens (**Fig. 4**): a whole-transcriptome enhancer screen (Gasperini *et al*., 2019), an essential-scale gene-repression screen (Replogle *et al*., 2022), a targeted TAP-seq enhancer screen (Schraivogel *et al*., 2020) and a beeSTING-seq base-editing screen (Morris *et al*., 2023).

In the IGVF interlaboratory evaluation, four laboratories used different single-cell technologies to profile aliquots of WTC11 iPSCs from two biological replicates transduced with the same CRISPR interference (CRISPRi) library (**Fig. 1c**). We processed all four datasets with UniPerturb and compared mapping and QC summaries, guide assignments, and local and global inference results. We then assessed repression of the intended targets, the concordance of *trans* responses across datasets and their overlap with external transcription factor (TF) binding data from ChIP–seq (**Figs. 5 and 6**).

UniPerturb recovered published enhancer–gene links and transcriptional responses with assay-specific recipes. In the WTC11 interlaboratory evaluation, the same workflow produced consistent guide assignments, on-target effects and *trans* responses across technologies. Together, these evaluations show that UniPerturb accommodates differences in read structure, guide design and transcript coverage while recording the analytical choices needed to reproduce each result.

### Standardized metadata and a shared data format make analyses reproducible and portable

Single-cell CRISPR assays differ in which transcripts they measure, how they capture guides and whether they collect additional information, such as hashtags for sample identification. Tracking these differences across libraries and sequencing runs is what allows an analysis to be reproduced across experimental conditions and sites. UniPerturb therefore takes four structured inputs (**Fig. 2**): a samplesheet that links libraries and metadata, SeqSpec files that describe read structure, a guide metadata table that identifies perturbations and their targets, and a run configuration that records analytical settings and computing resources. From these inputs, it produces shareable MuData objects and standardized result tables.

**Figure 2.**
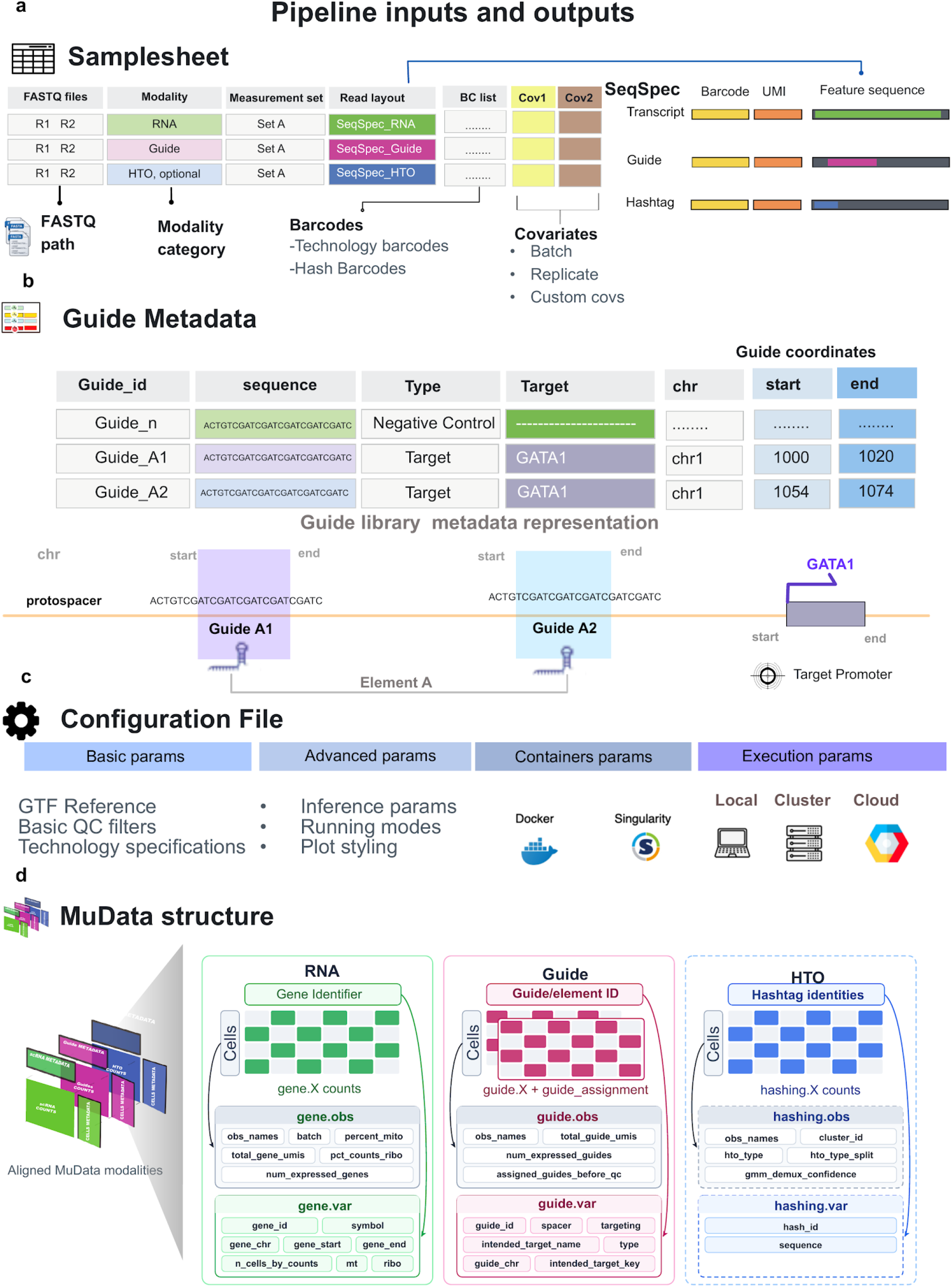
UniPerturb inputs and the structure of the output MuData object. **a**, The samplesheet groups RNA, guide and optional hashtag oligonucleotide (HTO) libraries from the same capture into a measurement set. It links each library to its FASTQ files and SeqSpec read layout, and records barcode lists and measurement-set covariates. The example read layouts distinguish the cell barcode, unique molecular identifier (UMI) and feature sequence. **b**, Guide metadata links each guide identifier and spacer sequence to its targeting or control status, intended target and genomic coordinates. The schematic distinguishes individual protospacer intervals from the element targeted by multiple guides. **c**, The run configuration specifies the reference annotation, quality-control settings, assay and inference options, software containers and execution environment. **d**, The MuData object aligns RNA, guide and optional HTO measurements by cell barcode. Each modality stores a cell-by-feature count matrix, cell annotations (obs) and feature annotations (var). The guide modality also stores guide assignments. Examples below the matrices show a set of annotations associated with each modality.

The samplesheet organizes pipeline execution around measurement sets, each grouping the RNA, guide and optional HTO libraries prepared from the same single-cell capture (**Fig. 2a**). Each row identifies the modality and FASTQ paths and points to its SeqSpec file. The samplesheet also links the cell-barcode onlist (the list of valid barcodes) and guide metadata, plus a separate hashtag feature map for hashed assays. Sequencing runs and lanes retain their identifiers. Replicate labels and custom covariates can be supplied at the measurement-set level and used in inference when configured.

Read structure varies across library technologies and between modalities within an assay. UniPerturb uses SeqSpec to record the positions of the cell barcode, unique molecular identifier (UMI) and feature sequence for each library (Booeshaghi, Chen and Pachter, 2024). These fields can occupy different intervals of the same read or fall on different mates of a paired-end library. The feature region can contain transcript-derived cDNA, a captured guide sequence or a hashtag sequence, depending on the modality. The workflow translates the specified intervals into the settings used by the quantifier to extract the corresponding fields. A new read layout can therefore be supported by writing a new SeqSpec file, without changing the workflow itself.

Guide metadata connects the captured feature to the perturbation being tested and identifies the controls used to interpret its effect (**Fig. 2b**). The table records a stable guide ID, the captured spacer sequence, the guide’s targeting or control status and, where applicable, the coordinates of both the protospacer and the intended element. Because these two sets of coordinates are recorded separately, several guides can target the same regulatory element while keeping their own identifiers, and effects can be tested by guide or by element. In the default control-selection mode, cells carrying only non-targeting guides serve as the reference in low-multiplicity-of-infection (low-MOI) or single-guide designs. In high-MOI designs, where cells carry multiple guides, the reference is generally all cells lacking the perturbation (i.e., the complement set). Non-targeting guides also support separate calibration checks when enabled.

The run configuration records the reference annotation, assay settings, QC thresholds, analysis mode and the methods used for guide assignment and perturbation inference (**Fig. 2c**). Keeping these settings explicit lets laboratories reproduce a run or vary an analysis decision while retaining the same assay description. For example, users can require a minimum RNA UMI count per cell and set an upper limit on the fraction of counts from mitochondrial genes. They can use standard RNA quantification or quantify nascent and mature RNA separately, and choose whether to include reads that map to more than one reference target. For proximity-based local tests, they can set the maximum genomic distance used to select candidate perturbation–gene pairs.

Nextflow uses container images to package the software dependencies for workflow stages, which makes runs reproducible across computing environments. UniPerturb supplies execution profiles for local runs (local), Slurm clusters (slurm) and Google Batch (google). Laboratories can switch profiles while reusing the same analytical configuration and container versions. Site-specific settings control job queues, storage, CPU and memory requests and, where applicable, GPUs for stages such as transcriptome-wide inference. Nextflow also provides executors for AWS Batch, Azure Batch and many other cloud environments (Di Tommaso *et al*., 2017).

Given that a Perturb-seq screen measures at least two modalities in the same cells, transcripts and guides, and sometimes sample hashtags as well, the analysis has to keep them linked at every step. Each modality has its own feature set, and some cells may lack reads in one of them. If these measurements are kept as separate count matrices and barcode-indexed tables, cell identifiers and their ordering must be reconciled after each filtering step and each transfer between tools, an error-prone process. MuData avoids this by storing all modalities, with their counts and annotations, in a single HDF5 file (.h5mu) indexed by a shared set of cells (Bredikhin, Kats and Stegle, 2022). The same file can be opened in Python with muon or in R with packages such as MuData or MuDataSeurat, so collaborators work from identical data.

UniPerturb combines these modalities across measurement sets in MuData, where each contributes a cell-by-feature matrix with cell annotations (obs) and feature annotations (var) (**Fig. 2d**). The RNA modality holds UMI counts, with per-cell RNA depth, detected genes and mitochondrial fraction, and per-gene identifiers and genomic coordinates. The guide modality holds raw guide UMI counts and a separate binary guide-assignment layer, with per-cell summaries of guide support and the identities of each guide and its intended element. In hashed runs, the HTO modality holds hashtag counts, cell-level demultiplexing calls and, when available, confidence scores, together with hashtag identifiers and reference sequences. Because each stage adds its results to this object, the final file documents the analysis from quantification to inference and shows which retained cells, assigned guides and tested pairs contributed to each reported guide- and element-level effect.

Together, these inputs make a run reproducible across libraries and computing environments, and the shared output format makes its results portable. Laboratories can exchange analyses with the metadata and cell-level records needed to reconstruct how each result was obtained.

### A modular workflow maps reads, filters cells, assigns guides and infers perturbation effects

UniPerturb is a flexible, modular pipeline in which read quantification, cell quality control, guide assignment and inference run as separate, configurable stages (**Fig. 3**). Its inputs are the FASTQ files and the metadata described above (samplesheet, SeqSpec files, guide metadata table and run configuration; **Fig. 3a**). Its outputs are a final MuData object holding the counts, guide assignments and inference results, tables of perturbation effects at guide and element resolution, and a dashboard for reviewing the run. Estimating perturbation effects requires identifying which cells carry each guide and which cells and genes have enough support for testing. Ambient guide reads, low-quality droplets and uneven coverage can affect those decisions. Each stage therefore records its outputs so that an effect estimate can be traced to the cells, guides and genes used to obtain it.

**Figure 3.**
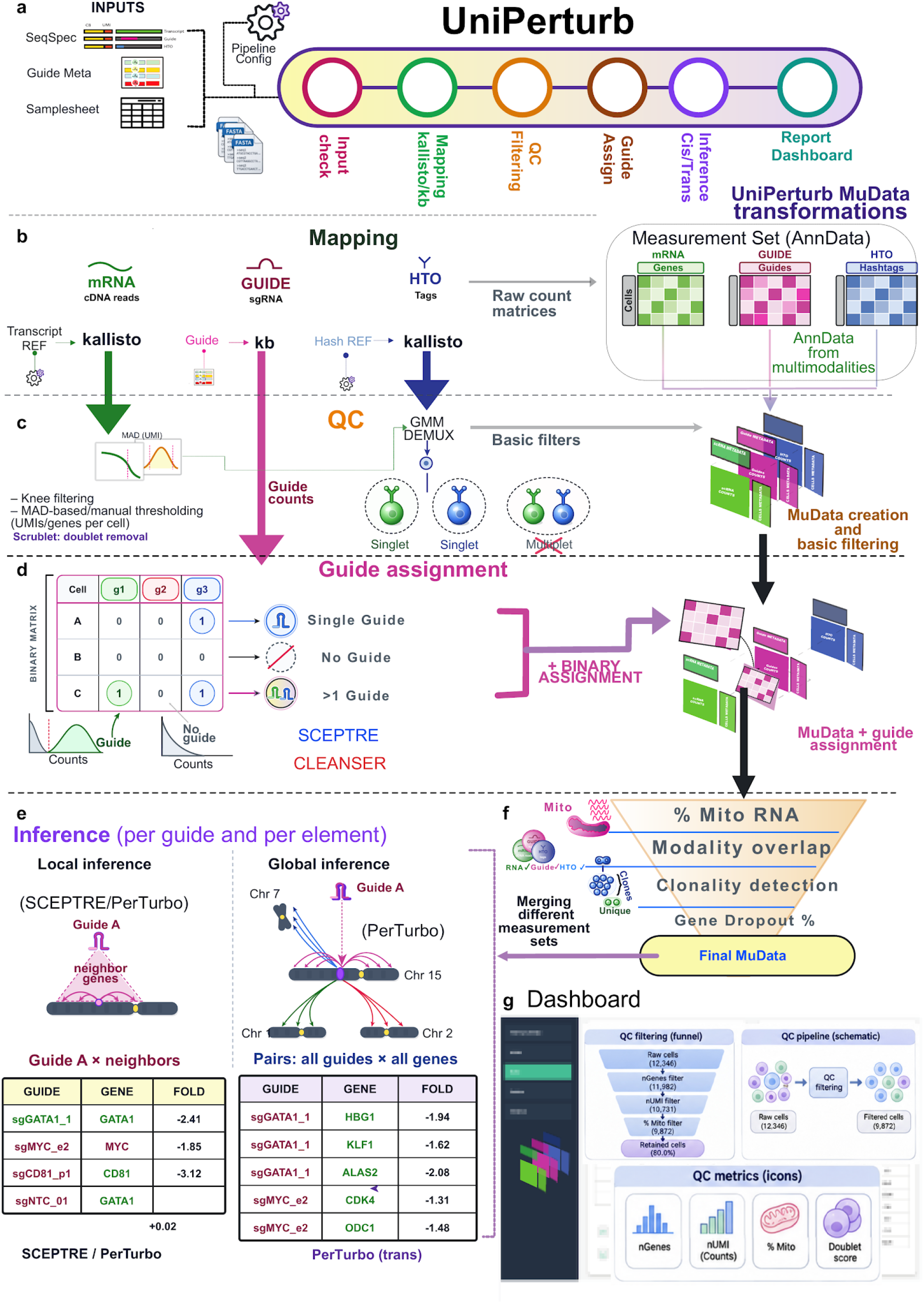
UniPerturb workflow for processing and analyzing single-cell CRISPR screens. **a**, Pipeline inputs and stage overview. Paired FASTQ files and standardized metadata (SeqSpec, guide metadata, samplesheet, and pipeline configuration) undergo an initial input check to verify file links and read layouts before proceeding through mapping, QC filtering, guide assignment, inference, and dashboard reporting. **b**, Modality-specific read mapping. Transcript cDNA reads, guide sgRNA reads, and optional hashtag oligonucleotide (HTO) tags are quantified independently using kb against their respective references, producing raw count matrices stored as modality-specific AnnData objects per measurement set. **c**, Per-measurement-set QC and MuData assembly. Cells are filtered using barcode-rank knee calling, median absolute deviation (MAD)-based or manual UMI and gene thresholds, and doublet detection via Scrublet (unhashed runs) or GMM-Demux (hashed runs, classifying singlets and multiplets), before aligning modalities into a MuData object. **d**, Guide-to-cell assignment. Raw guide UMI counts are converted into a binary guide-assignment matrix (classifying cells with zero, one, or multiple guides) using SCEPTRE or CLEANSER and added as a dedicated layer in MuData. **e**, Local (*cis*) and global (*trans*) perturbation inference. Perturbation effects are estimated at guide and element resolution using SCEPTRE and PerTurbo for local neighboring genes and PerTurbo for transcriptome-wide gene pairs, generating standardized effect-size tables. **f**, Measurement-set pooling and final filtering. Following guide assignment, measurement sets are merged and filtered by mitochondrial RNA fraction, modality overlap, optional clonality detection, and gene dropout/prevalence thresholds to produce the final filtered MuData object for inference. **g**, Interactive execution dashboard. The dashboard tracks pipeline progress and summarizes QC metrics across stages, including cell-retention funnels, QC schematics, and per-cell metric distributions (detected genes, UMIs, mitochondrial fraction, and doublet scores).

Before running the full workflow, an input check lets users confirm that the samplesheet links each modality to the intended FASTQ files and that the SeqSpec extraction rules match the observed read structure (**Fig. 3a**). On sampled reads, SeqSpecCheck reports the likely read, orientation and position of guide and, where applicable, hashtag features. It also shows recurring flanking sequences, which can help identify a spacer tag in guide assays that use one. A trial run on a single measurement set lets users review these diagnostics before processing all libraries.

For standard assays, the mapping stage uses *kallisto-bustools* (kb count) to quantify RNA against a transcriptome index and a transcript-to-gene map (**Fig. 3b**). Guide reads are quantified in feature-barcode mode using a separate index built from the captured spacers in the guide metadata with kITE (Booeshaghi *et al*., 2024). In hashed assays, the same feature-barcode workflow counts HTO reads against an independent index built from the hashtag sequences in the HTO feature map. SeqSpec provides the read coordinates used to extract the cell barcode, UMI and feature sequence. The underlying RNA preprocessing workflow was previously benchmarked against Cell Ranger and other tools and shown to be efficient across RNA datasets (Melsted *et al*., 2021). The output at this stage comprises raw count matrices stored as modality-specific AnnData objects with measurement-set identifiers. Shared barcodes allow the modalities to be linked during QC.

RNA QC is applied per measurement set (**Fig. 3c**). Configurable options include barcode-rank knee cell calling, minimum RNA UMI counts, and filters on RNA depth and detected genes based on median absolute deviation or user-specified thresholds. In runs without hashtags, Scrublet can flag predicted RNA doublets (Wolock, Lopez and Klein, 2019). In hashed runs, GMM-Demux uses HTO counts to classify droplets as singlets, multiplets or negatives (Xin *et al*., 2020). UniPerturb aligns the RNA, guide and optional HTO matrices by cell identifier in MuData and checks RNA–guide barcode overlap before assignment. The HTO calls remain available for later cell filtering.

While raw guide UMIs reflect sequencing depth, determining cell-specific guide membership requires additional processing. UniPerturb converts those counts into guide-to-cell calls with CLEANSER or SCEPTRE (**Fig. 3d**). CLEANSER uses capture-specific models of native and ambient guide signal and a configurable posterior threshold (Liu *et al*., 2025). SCEPTRE uses a maximum-count rule in low-MOI mode and a mixture model in high-MOI mode, with adjustable posterior cutoff and fitting restarts in the mixture model (Barry *et al*., 2021). The resulting binary matrix is written to a separate guide-assignment layer in MuData. It records zero, one or multiple assignments per cell and supports cell-selection rules suited to single-guide or multi-guide screens.

UniPerturb pools the measurement sets after guide assignment and retains their source labels (Fig. 3f). The pipeline applies the configured guide-support criteria and, in hashed assays, can require HTO singlets with adequate support within each set. Optional clone detection uses the overlap of assigned guide barcodes to identify likely clonal cells (Wang *et al*., 2022). Configured mitochondrial and gene-prevalence filters further define the cell and gene sets used for inference. When embedding QC is enabled, PCA and UMAP plots help inspect batch structure and the consequences of filtering. The result is the final MuData object used for inference.

Inference is then run at two scales. Local (*cis*) analysis tests a specified set of perturbation–gene pairs, defined by study design or by genomic proximity using the guide metadata and gene annotation (**Fig. 3e**). Global (*trans*) analysis tests across the measurable transcriptome, allowing responses on distal regions or other chromosomes to be measured. In the default mode, SCEPTRE and PerTurbo report local results, and PerTurbo reports global results. Both analyses use the retained MuData counts, binary assignments and configured covariates.

A run ends with three outputs. The final MuData stores the inference results alongside the measurements and assignments. Separate tables report guide- and element-level effects. The third output, the execution dashboard (**Fig. 3g**), updates as Nextflow tasks run and QC outputs become available. It organizes results by stage, showing mapping and barcode-overlap summaries, cells retained at each filter, guide assignments, and inference and control summaries, together with the QC plots described above. Reviewing these outputs alongside execution status helps users identify mismatched read specifications, poor library recovery or unexpectedly stringent thresholds.

Together, the modular stages and the shared MuData representation let UniPerturb combine tools across stages while keeping each analytical decision traceable to the data used for inference.

### Validated recipes extend UniPerturb to diverse screen modalities, technologies and biological applications

UniPerturb provides “recipes” that adapt the workflow to different perturbation modalities, single-cell technologies and biological applications, and here we validate them on public data. A recipe is the set of input specifications and analysis settings for one assay design. Published single-cell CRISPR screens provide reference results for testing whether an analysis workflow recovers the biological effects reported for an assay. The deposited data can also support additional questions when the relevant measurements are available. We selected four public datasets to evaluate UniPerturb recipes for enhancer mapping, large-scale gene perturbation, targeted Perturb-seq and base editing (**Fig. 4**).

**Figure 4.**
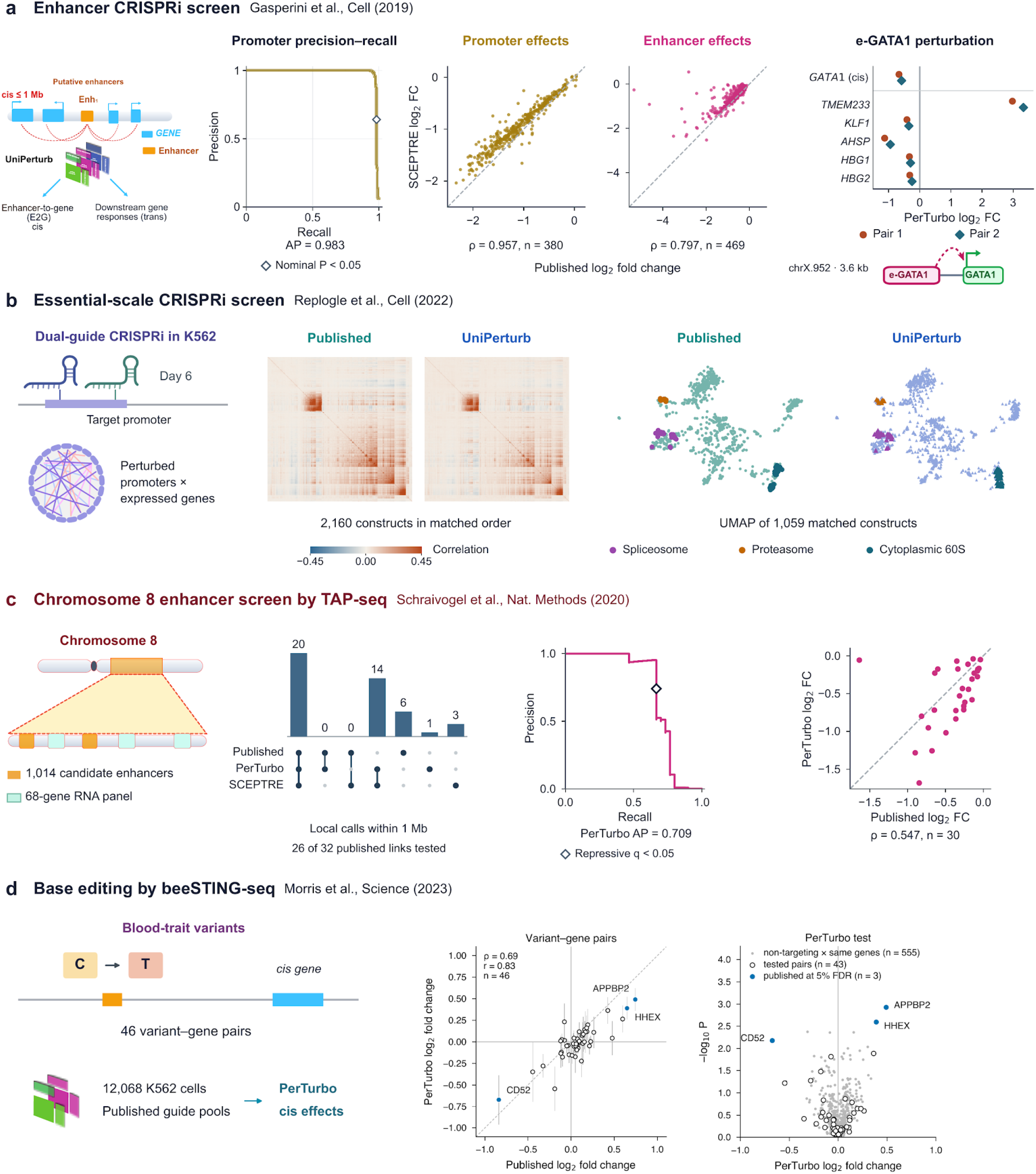
Reanalysis of four published single-cell perturbation screens. **a**, Enhancer CRISPRi in K562 cells (Gasperini et al., 2019). In each row, the schematic at left summarizes the screen design. The precision–recall curve compares 380 intended promoter–gene pairs with 5,590 other tested promoter–gene pairs lacking a published repressive call. The diamond marks repressive SCEPTRE effects at nominal P < 0.05. The scatterplots compare published and SCEPTRE log₂ fold changes for the 380 promoter controls and 469 high-confidence enhancer–gene links. Dashed lines indicate equal estimates. At right, points show PerTurbo effects for two guide pairs targeting e-GATA1. GATA1 was tested locally and the five autosomal genes were tested in the global analysis. Filled symbols indicate q < 0.10 in the corresponding analysis. **b**, Day-6 essential-scale K562 CRISPRi screen (Replogle et al., 2022). The published profiles are the authors’ normalized day-6 pseudobulk expression profiles. UniPerturb profiles are global PerTurbo effect estimates from RNA and guide counts independently quantified from the raw FASTQs. Heatmaps show pairwise correlations between 2,160 dual-guide perturbation profiles. Both matrices follow the order obtained by clustering the published profiles. The color scale saturates at ±0.45. The UMAPs show the 1,059 constructs that passed the embedding filters. Each point represents one construct. Matching colors identify spliceosome, proteasome and cytoplasmic 60S ribosomal genes in the two embeddings. **c**, Chromosome 8 TAP-seq enhancer screen (Schraivogel et al., 2020). UpSet plot, overlap of published links with repressive PerTurbo and SCEPTRE calls at q < 0.05 among pairs tested within 1 Mb. This comparison includes 26 of the 32 published links. Each bar counts pairs called by exactly the analyses indicated by the connected dots. Precision–recall curve, recovery of the 30 testable published links across the chromosome 8 panel as a function of the PerTurbo significance threshold. The diamond marks repressive calls at q < 0.05. Scatterplot, published and PerTurbo log₂ fold changes for the same 30 links. The dashed line indicates equal effect estimates. **d**, beeSTING-seq base editing in K562 cells (Morris et al., 2023). The scatterplot compares published and PerTurbo log₂ fold changes for 46 predefined variant–gene pairs using exon-derived RNA counts, the published set of 12,068 cells and the published guide pools. Bars show ±1 PerTurbo standard error. The dashed line indicates equal estimates. The volcano plot shows the 46 pairs alongside 555 non-targeting control pairs tested against the same genes. Blue points mark the three pairs reported at 5% FDR in the original study.

Gasperini et al. (2019) used high-multiplicity CRISPR interference and whole-transcriptome single-cell RNA sequencing to map the genes regulated by candidate enhancers in K562 cells. Their at-scale screen targeted 5,779 candidate enhancers and profiled 207,324 cells. Testing expressed genes within 1 Mb of each enhancer yielded 664 repressive enhancer–gene links at 10% empirical FDR, including 470 high-confidence links supported across experiments or by independent guides. We downloaded the public Gasperini dataset (GEO GSE120861) and reanalyzed the at-scale screen with UniPerturb (**Fig. 4a**, left).

The reanalysis yielded usable estimates for 380 of 381 intended promoter–gene pairs and 469 of 470 high-confidence enhancer–gene links. Requiring a negative effect and nominal P < 0.05 recovered 373 promoter controls and 419 published enhancer–gene links. The promoter controls were readily distinguished from other tested promoter–gene pairs lacking a published repressive effect (average precision = 0.983). Spearman correlations with the published log₂ fold changes were 0.957 and 0.797, respectively (**Fig. 4a**, middle).

Gasperini et al. focused their enhancer–gene tests on *cis* effects and also used clustering to look for global expression shifts. We extended the analysis to individual autosomal responses to e-GATA1, an enhancer 3.6 kb upstream of GATA1 (**Fig. 4a**, right). Local PerTurbo estimated 37.0% and 33.3% lower GATA1 expression for the two independent guide pairs targeting this enhancer, compared with 39.5% repression in the published analysis. At a screen-wide q < 0.10, global PerTurbo identified 431 and 325 autosomal responses for the two pairs. All 240 genes significant for both pairs changed in the same direction. TMEM233, the largest increase in the first pair’s *trans* profile, was also significant for the second pair. Both pairs reduced expression of KLF1, AHSP, HBG1 and HBG2, consistent with a broader erythroid response to perturbing e-GATA1.

UniPerturb recovered published enhancer–gene and promoter–gene effects in a screen where individual cells carried multiple perturbations. Extending the analysis to autosomal genes identified responses that recurred across both e-GATA1 guide pairs, including reduced expression of erythroid genes. This shows how a published enhancer screen can be reused to connect a local regulatory effect to a broader transcriptional response.

Large-scale gene-perturbation screens use the similarity between transcriptional responses to group genes by function. Replogle et al. (2022) profiled K562 cells after CRISPRi repression of genes with dual-guide constructs and direct guide capture. We reprocessed their day-6 essential-scale screen from sequencing reads (48 GEM groups; 310,385 cells in the published dataset), treating the two guides in each construct as one perturbation and testing each perturbation against the expression of all genes with PerTurbo (Fig. 4b, left).

UniPerturb retained 244,549 cells from the day-6 screen. Of the 1,441 on-target pairs significant in the authors’ day-8 genome-scale screen, 1,432 could be evaluated in our day-6 reanalysis. PerTurbo recovered 1,358 with the same direction of effect at q < 0.05. Median on-target knockdown was 81%.

The day-6 expression profiles also preserved the functional groupings seen in the original analysis. Across 2,160 dual-guide constructs, trans responses were more strongly correlated between analyses for the same construct than for constructs targeting different genes (median Spearman’s ρ = 0.53 and 0.01, respectively). The two correlation matrices showed similar block structure. In separate embeddings of 1,059 constructs, perturbations of spliceosome, proteasome and cytoplasmic 60S ribosomal genes grouped by complex in both analyses (Fig. 4b).

Targeted Perturb-seq (TAP-seq) enriches a predefined set of transcripts to improve coverage of genes selected for a screen. In enhancer mapping, this panel defines which genes can be tested for a response to enhancer perturbation. We evaluated the UniPerturb recipe on the K562 CRISPRi screen of Schraivogel *et al*. (2020), which targeted 1,014 candidate enhancers on chromosome 8 and measured a panel of 68 target genes (**Fig. 4c**, left).

The recipe quantified targeted RNA and guide counts from the sequencing reads and used the resulting guide-to-cell assignments to estimate local effects with SCEPTRE and PerTurbo and panel-wide effects with PerTurbo. The processed dataset comprised 91,407 cells. We compared the element-level results for pairs whose enhancer and target gene were both on chromosome 8 with the published links in **Supplementary Table 3** of Schraivogel *et al*.

Schraivogel et al. reported 32 enhancer–gene links in their chromosome 8 TAP-seq screen. Two target genes were absent from our expression matrix, leaving 30 links we could assess across chromosome 8. Of these, 26 fell within the 1-Mb window used to compare SCEPTRE and PerTurbo. Both methods recovered the same 20 of those 26 links and called 14 additional pairs in common (**Fig. 4c**, left). These additional pairs remain candidates, and we therefore interpret overlap with the published calls as a measure of agreement between analyses.

We used PerTurbo for the chromosome-wide comparison because it provided finite effect estimates for all 30 assessable published links, whereas some local SCEPTRE estimates were non-finite. PerTurbo called 27 repressive links across chromosome 8, including 20 of the 30 published links. The published links ranked highly among the tested pairs (average precision = 0.71), and their estimated effect sizes were moderately correlated between analyses (Spearman’s ρ = 0.55; **Fig. 4c**, middle and right).

Once a regulatory element has been linked to a gene, base editing can test whether a specific variant within that element changes the gene’s expression. Morris et al. used base editing in K562 cells to test whether 46 fine-mapped blood-trait variants altered expression of the genes implicated by their earlier CRISPRi screen. To compare effect estimates for these 46 predefined variant–gene pairs, we retained the 12,068 cells and guide pools from the published analysis. We re-quantified exonic RNA, assigned guides from corrected kallisto counts using lane- and guide-specific thresholds, and estimated cis effects with PerTurbo (**Fig. 4d**).

Across the 46 pairs, PerTurbo and published log₂ fold changes were correlated (Spearman’s ρ = 0.69), with 28 pairs agreeing in direction. All three effects reported at 5% FDR in the original study agreed in direction and were smaller in magnitude in our reanalysis. Expression increased for APPBP2 and HHEX and decreased for CD52. None of the 46 pairs met 5% FDR with PerTurbo. At 10% FDR, the increases in APPBP2 and HHEX met the threshold (q = 0.055 and 0.058, respectively), while the decrease in CD52 fell just outside it (q = 0.102).

Across the four screens, the reanalyses recovered published enhancer–gene links, functional groupings of gene perturbations and the direction of the three reported base-editing effects. For beeSTING-seq, this comparison used PerTurbo with the published cell set and guide pools.

### UniPerturb recovers concordant perturbation effects across four single-cell technologies

We next compared four single-cell technologies using WTC11 iPSCs. Two independently grown populations were transduced with the same CRISPRi library, and four IGVF centers profiled aliquots using different library preparation strategies (**Fig. 5a**). These included three commercial kits (10x Genomics) covering 3′ and 5′ capture (5′ HT v2 with hashtag oligos, 3′ v3.1 and 5′ GEM-X v3) and one open-source protocol (CC-Perturb-seq).

**Figure 5.**
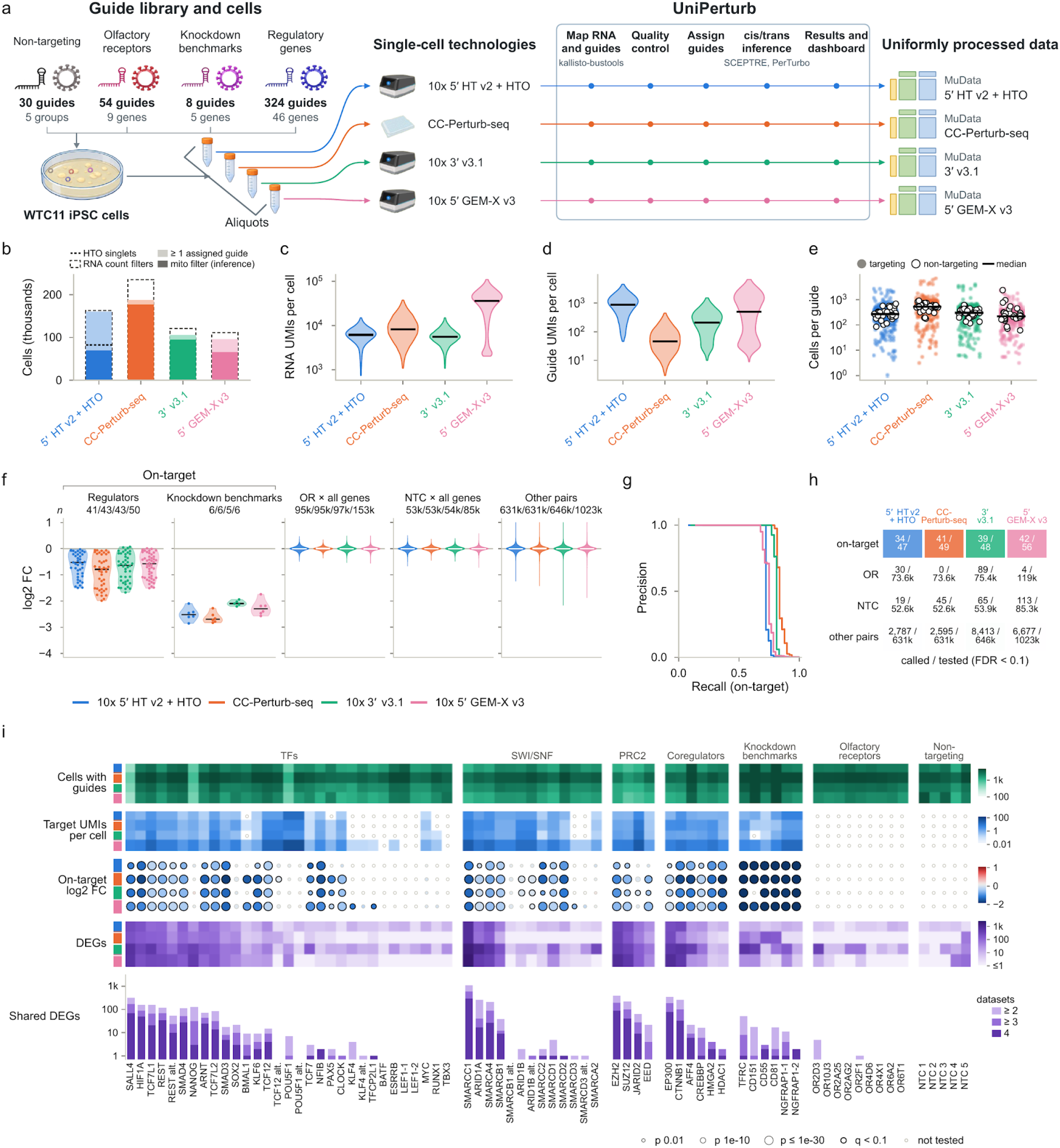
Recovery of intended targets and shared expression responses across four WTC11 perturbation datasets. **a**, Four centers profiled aliquots from a WTC11 iPSC CRISPRi experiment with two biological replicates. The library comprised 324 guides targeting 46 regulatory genes, 8 knockdown benchmark guides targeting 5 genes, 54 guides targeting 9 olfactory receptor (OR) genes, and 30 non-targeting control (NTC) guides grouped into 5 sets. Each dataset was processed independently with UniPerturb. **b–e**, Cell and guide recovery. Panel b shows cells passing RNA count filters (dashed outline), cells with at least one assigned guide (light fill), and cells passing the mitochondrial filter and retained for inference (dark fill). The dotted line indicates hashtag singlets in the hashed dataset. Panels c and d show RNA and guide UMIs per cell, respectively. Panel e shows cells per guide for targeting (filled) and non-targeting (open) guides. Horizontal lines indicate medians. **f**, Distributions of PerTurbo log₂ fold changes for tested element–gene pairs. On-target effects are shown separately for regulators and knockdown benchmarks. Each point represents one tested element and its intended target gene. The remaining distributions show OR elements against all genes, NTC sets against all genes, and all other pairs. Horizontal lines indicate medians. Counts are given in dataset order. **g, h**, Precision and recall of intended-target pairs against OR and NTC pairs, ranked by P value (g), and pairs called at empirical FDR < 0.1 out of pairs tested (h). On-target pairs include both regulators and knockdown benchmarks. OR2D3 and OR2F1, which had excess calls in multiple datasets, were excluded from the OR controls in g and h. **i**, Perturbation elements are grouped by library category. The first four tracks show cells carrying the element’s guides, target-gene UMIs per cell, on-target log₂ fold change, and number of differentially expressed genes (DEGs), with one row per dataset. For on-target effects, dot size encodes P value, dark outlines indicate q < 0.1, and open circles mark untested pairs. The bottom bars count all genes called as DEGs in the same direction for a given targeting element in at least two, at least three, or all four datasets at empirical q < 0.1. Genes responding to multiple elements contribute to each applicable element. The thresholds are cumulative. Across the 54 regulator elements, 4,252 element–gene pairs were shared by at least two datasets and 875 by all four.

The guide library consisted of 324 guides targeting the promoters of 46 genes encoding transcription factors (TFs; 26 genes, including the core pluripotency factors and effectors of the WNT, TGF-β, hypoxia and circadian pathways), chromatin remodelers (ten subunits of SWI/SNF), members of the Polycomb repressive complex 2 (PRC2; four genes) and coregulators (EP300, CREBBP, HDAC1, HMGA2, AFF4 and CTNNB1); as well as 8 previously validated guides against five genes serving as knockdown benchmarks, 54 negative control guides targeting nine olfactory receptor (OR) genes and 30 non-targeting control (NTC) guides. For analysis, guides were grouped by target promoter into 69 targeting elements (31 for TFs, 13 for SWI/SNF, four for PRC2, six for coregulators, six for knockdown benchmarks and nine for OR genes), and the NTC guides into five sets.

We processed all four datasets with the same UniPerturb workflow and tools, and the modular inputs made this simple. SeqSpec files let us handle the different read structures without changing the workflow, and the run configuration let us set the assay-specific flags and QC thresholds suggested by each data producer, since the datasets differed in chemistry and sequencing depth. To evaluate the methods, we compared (i) cell and guide recovery (**Fig. 5b–e**), (ii) the strength and significance of on-target knockdown across elements (**Fig. 5f–h**) and (iii) the number of significant transcriptome-wide differentially expressed genes (DEGs) for each perturbation (**Fig. 5i**).

We recovered 66,028–177,305 cells in each library passing filtering for RNA counts, at least one assigned guide RNA and additional QC filters (**Fig. 5b**). In the library with hashtag oligos, these were used to remove likely multiplets. The filtered cells contained a median of 5,523–8,142 transcripts (UMIs), with the exception of the 5′ GEM-X v3 library, which contained 36,123, presumably owing to greater sequencing depth (**Fig. 5c**).

Median guide coverage ranged from 47 to 868 UMIs per cell, with CC-Perturb-seq being the lowest and 5′ HT v2 being the highest (**Fig. 5d**). Despite this variation, we recovered comparable numbers of cells bearing each guide overall (median of 216–520 cells per guide; **Fig. 5e**). This enabled us to qualitatively compare analysis results across datasets, although we note that the preparation of libraries by different teams across different centers prevents us from ascribing any observed differences to library preparation methodology alone.

UniPerturb yielded 47–56 targeting elements whose on-target genes passed gene-level quality control in each dataset. We used these to compare the strength of on-target knockdown of each element on its intended target gene (**Fig. 5f**). Among regulator elements, median knockdown was 42% with CC-Perturb-seq and 31–36% with the other technologies. The knockdown benchmarks showed stronger repression, with median knockdown of 77–85% across datasets. Conversely, OR and NTC elements produced little effect on average, and the remaining element–gene pairs were likewise centered at zero (**Fig. 5f**). To assess the ability of our analysis pipeline to distinguish signal from noise in each dataset, we compared on-target pairs against negative control pairs, defined as OR and NTC elements tested against all expressed genes, after excluding OR elements with excess calls in multiple datasets (126,144–204,624 pairs per dataset; **Fig. 5g** and **Supplementary Fig. S3a,b**). CC-Perturb-seq ranked highest in terms of threshold-free classification accuracy (area under the precision–recall curve of 0.84, compared with 0.73–0.81; **Fig. 5g**) and true positive recovery at an empirical false discovery rate (FDR) of 10% (41 of 49 on-target pairs, or 84%, compared with 72–81%; **Fig. 5h**).

We also ran a DEG analysis for all element–gene pairs to quantify the impact of each perturbation across the entire transcriptome (**Fig. 5i**). At an empirical FDR of 10%, 2,595–8,413 pairs per dataset were significant after excluding intended-target pairs and pairs involving OR or NTC elements (0.4–1.3% of those tested; **Fig. 5h**). In general, the perturbations with the strongest transcriptome-wide effects were shared across all four datasets: seven elements (SMARCC1, EZH2, EP300, SALL4, SUZ12, SMARCA4 and HIF1A) had more than 100 DEGs in every dataset, and the number of DEGs per element was correlated between each pair of datasets (Spearman ρ = 0.66–0.84; **Supplementary Fig. S5a**). By category, the PRC2 elements had the most DEGs (median of 84–248 per element across datasets), whereas within the TF, SWI/SNF and coregulator groups a subset of elements accounted for most of the effects, such as SALL4, HIF1A, REST and NANOG among the TFs, SMARCC1, SMARCA4 and ARID1A within SWI/SNF, and EP300 and CTNNB1 among the coregulators. There was extensive sharing of individual DEGs across datasets: 4,252 regulator element–gene pairs were significant with the same direction of effect in at least two datasets and 875 in all four, compared with 355 and fewer than one expected by chance, and 43 of the 54 regulator elements had at least one such shared gene (Fig. 5i). These counts include genes that responded to multiple regulators.

Perturbations with many DEGs usually showed strong on-target knockdown, but not always. We noted that several known pluripotency factors such as NANOG, POU5F1 and SOX2 showed limited detectable on-target knockdown (log₂ fold change of −0.15 to 0.07), despite comparable baseline expression levels of these genes to others whose knockdown was detected. However, the numbers of cells carrying guides for NANOG, POU5F1 and SALL4 were markedly lower, with a milder reduction for the PRC2 components and SMARCC1 (**Fig. 5i**). The cells were cultured for approximately 20 days between infection and freezing, before distribution to the centers, and depletion of the core pluripotency factors was anticipated in the design of the library. This is consistent with their role in maintaining pluripotency and self-renewal, and suggests that cells with the strongest knockdown lost self-renewal or were outcompeted, and dropped out of the population before profiling.

There were also strong knockdowns that produced few DEGs, such as SMARCD2, NFIB and HDAC1 (log₂ fold change of −0.96 to −1.99; 1–12 DEGs). The knockdown benchmarks likewise showed the strongest on-target effects in the library (log₂ fold change of −1.74 to −2.85) but shared few DEGs across datasets. Conversely, limited detected knockdown could generally be ascribed to low expression of the target gene (17 of the 44 undetected element–dataset pairs had fewer than 0.5 target UMIs per cell, and a further 7–9 target genes did not pass quality control in each of the three datasets with lower RNA coverage), or to the second of two promoters targeted for the same gene (14 of 44). As expected for negative controls, OR and NTC elements produced few DEGs, with some exceptions: OR elements had 0–10 DEGs in three datasets, three OR elements had 48–271 DEGs in the 3′ v3.1 dataset, and individual NTC sets had up to 65 genes below the significance threshold. We also down-sampled the data to obtain matched numbers of cells and UMIs per cell and obtained qualitatively similar results to those above, albeit with weaker overall signal, as expected (**Supplementary Fig. S1**). Restricting the analysis to cells with a single assigned guide yielded on-target recovery of 70–88% across the four datasets (**Supplementary Fig. S2g**).

Together, these analyses show that UniPerturb gives consistent results across the four technologies, with comparable numbers of cells per guide, detection of 72–84% of on-target effects and 4,252 element–gene pairs shared by at least two datasets.

### UniPerturb recovers transcriptome-wide responses that match the known biology of the perturbed regulators

Finally, we evaluated whether the transcriptome-wide DEGs detected in each dataset reflected the known biology of the perturbed regulators. In the absence of qPCR validation data for the guides in this library, we tested whether the DEGs for each perturbation were enriched for the expected targets of the perturbed regulator. We tested DEGs in either direction for enrichment in CollecTRI regulons and in genes with an ENCODE ChIP–seq peak within 10 kb of the transcription start site in human pluripotent cells (H1 or WTC11). For HIF1A, we used a published MCF-7 binding set. Because enrichment P values for large gene sets are difficult to interpret in isolation, we compared the enrichment for each regulator’s own knockdown against that of the same target set under perturbations of other regulators and control elements in the same dataset, as well as against a Bonferroni-corrected threshold (Fig. 6a,b).

**Figure 6.**
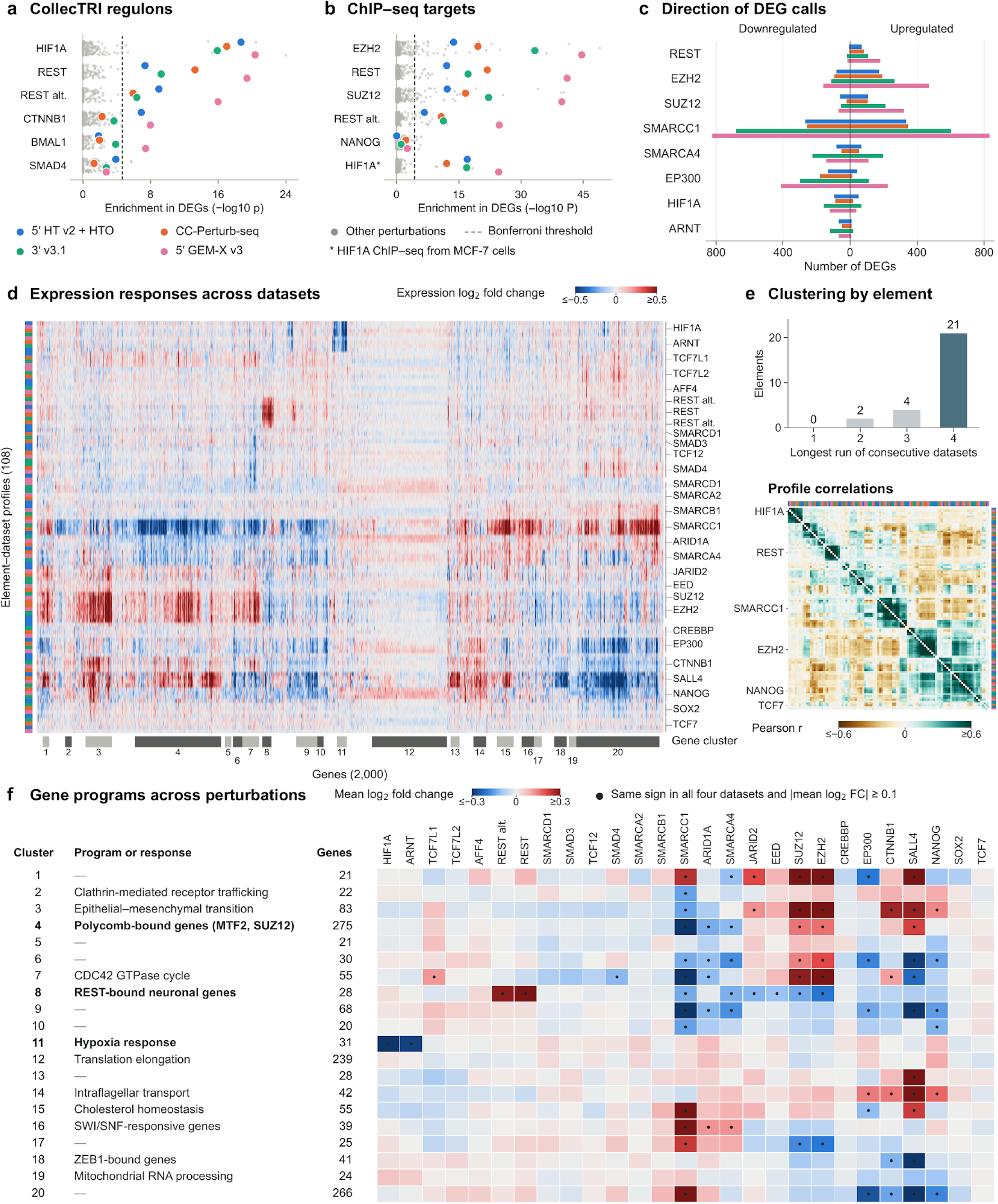
Regulatory targets and transcriptional responses across four WTC11 perturbation datasets. **a, b**, Enrichment of CollecTRI regulons (a) and ChIP–seq targets (b) among differentially expressed genes (DEGs). For b, target genes have an IDR-thresholded ENCODE ChIP–seq peak within 10 kb of the transcription start site in at least half of the available H1 or WTC11 experiments for that regulator. The asterisk marks the HIF1A exception, a published MCF-7 binding set from ChEA 2022. Each panel shows the six elements with the highest median enrichment across datasets for that resource. Colored points show enrichment of each regulator’s target set after knockdown of its corresponding element, one point per dataset. Gray points show the same target set under perturbations of other regulators or control elements. The horizontal position gives −log₁₀(P) from a one-sided hypergeometric test using the genes tested in that dataset. The dashed line marks the Bonferroni threshold for all element–target-set tests of that resource in a dataset (family-wise P = 0.05). **c**, Counts of upregulated and downregulated DEGs for eight perturbation elements at empirical q < 0.1. From top to bottom, the bars for each element show 5′ HT v2 + HTO, CC-Perturb-seq, 3′ v3.1 and 5′ GEM-X v3. Dataset colors are identified below a. Each bar extends left of zero by the number of downregulated genes and right by the number of upregulated genes. Its full length gives the total number of DEGs for that element in that dataset. **d**, Expression log₂ fold changes for the 2,000 genes most frequently called as DEGs, across 27 elements with a mean of at least 20 DEGs per dataset. Each row represents one element in one dataset. Rows and columns are ordered by hierarchical clustering using correlation distance and average linkage. The strip at left identifies the dataset. Labels at right mark runs of two or more adjacent profiles for the same element. The numbered bars below the heatmap identify the gene clusters shown in f. **e**, Top, the longest run of consecutive profiles for each of the 27 elements in d. Each element contributes once. Bottom, pairwise Pearson correlations between the 108 profiles across the 2,000 genes in d. The rows and columns of the correlation matrix show the 108 perturbation–dataset profiles in the same order as the rows of the heatmap in d. Colored strips indicate the dataset, and the diagonal is masked. Supplementary Fig. S5b labels all runs of four. **f**, Mean log₂ fold change for each gene cluster after knockdown of each element, averaged over the four datasets. A dot marks cells in which the sign agrees in all four datasets and the absolute mean log₂ fold change is at least 0.1. Bold rows identify the Polycomb, REST and hypoxia examples discussed in the text. A dash indicates a cluster without a program label. Supplementary Table S2 gives the enrichment terms, gene membership, cluster responses and profile order.

For the regulators with the strongest responses, the expected targets were recovered in all four datasets. REST-bound genes were enriched among the DEGs for both REST elements in every dataset (P = 8.2 × 10⁻⁴² to 2.0 × 10⁻⁷ across eight tests). Targets of the PRC2 members EZH2 (P = 2.3 × 10⁻⁴⁵ to 1.8 × 10⁻¹⁴) and SUZ12 (P = 1.5 × 10⁻⁴⁰ to 6.4 × 10⁻¹³) were also enriched in all four datasets (**Fig. 6b**). No ChIP–seq data from pluripotent cells were available for HIF1A, but genes bound by HIF1A in MCF-7 cells were enriched in all four datasets (P = 10⁻¹² to 10⁻²⁵). The only other perturbation with comparable enrichment for these genes was knockdown of ARNT, the dimerization partner of HIF1A (P = 10⁻⁹ to 10⁻¹⁸), which provides an internal check on *trans* effects that does not depend on external validation. The curated regulons gave similar results for HIF1A (P = 10⁻¹⁶ to 10⁻²⁰) and both REST elements (P = 10⁻⁶ to 10⁻¹⁹), and additionally for CTNNB1 in two of the four datasets (**Fig. 6a**). Among the weaker responses shown, the BMAL1 regulon exceeded the Bonferroni threshold in one dataset. Neither the SMAD4 regulon nor the NANOG-bound gene set exceeded that threshold in any dataset (**Fig. 6a,b**). For most other regulators, enrichment under their own knockdown was comparable to enrichment under other perturbations. Several had few DEGs or small target sets (**Supplementary Fig. S4a,b**). **Supplementary Fig. S4c** shows the analysis with alternative ChEA and ENCODE gene sets. ChIP–seq peaks from WTC11 itself were available for only five TFs in the library (SMAD3, SMAD4, TCF7, HMGA2 and AFF4), none of which produced a strong response, and their bound genes were not enriched, with a single exception among 20 TF–dataset combinations (**Supplementary Fig. S4b**).

The direction of effect also matched the known function of each regulator in every dataset. Knockdown of repressors mostly increased expression, with 86–94% of DEGs upregulated for REST and 64–83% for the PRC2 members EZH2 and SUZ12, whereas knockdown of activators mostly decreased expression, with 64–82% of DEGs downregulated for HIF1A, 83–89% for ARNT and 65–92% for the coactivator EP300 (**Fig. 6c** and **Supplementary Table S1**). This was even more pronounced among the known targets: for the primary REST element, REST-bound DEGs were upregulated in 335 of 356 gene–dataset observations. For HIF1A, bound DEGs were downregulated in 94 of 98 observations. In contrast, the SWI/SNF subunits SMARCC1 and SMARCA4 produced roughly equal numbers of up- and downregulated genes (44–57% upregulated).

We next compared the full transcriptional response to each perturbation across datasets. For the 27 elements with at least 20 DEGs per dataset on average, we collected the log₂ fold changes of the 2,000 genes most frequently called as DEGs, giving 108 element–dataset profiles (**Fig. 6d**). Hierarchical clustering placed the four datasets for the same element next to each other for 21 of the 27 elements, indicating that the responses were driven primarily by the identity of the perturbed regulator (**Fig. 6d,e**). Elements belonging to the same complex or pathway also clustered together, including HIF1A and ARNT, the PRC2 members EZH2, SUZ12, EED and JARID2, and the SWI/SNF subunits SMARCC1, ARID1A and SMARCA4 (**Fig. 6d,e** and **Supplementary Fig. S5b**).

To identify genes that responded together across perturbations, we hierarchically clustered the 2,000 genes by their log₂ fold changes across the 108 element–dataset profiles. We retained 20 clusters of 20–275 genes, together accounting for 1,413 genes. For each cluster, we summarized its mean response to each perturbation across the four datasets and tested for enrichment of pathway gene sets and transcription factor targets from published ChIP experiments (**Fig. 6d,f** and **Supplementary Table S2**). Knockdown of either HIF-1 subunit, HIF1A or ARNT, reduced expression of the same 31-gene cluster, which included 15 Hallmark hypoxia genes (cluster 11, BH q = 4 × 10⁻¹⁵). Both perturbations of the neuronal gene repressor REST increased expression of cluster 8. Of its 28 genes, 21 were bound by REST in H1 embryonic stem cells (BH q = 1.7 × 10⁻¹⁴), including VGF, STMN2 and INA. A cluster enriched for Polycomb targets increased after EZH2 or SUZ12 knockdown and decreased after SMARCC1 knockdown (cluster 4), consistent with the known antagonism between Polycomb and SWI/SNF. Other responses suggested broader consequences of perturbing these complexes. EZH2 and SUZ12 knockdown each increased expression of the mesenchymal markers VIM, CDH2 and FN1 in all four datasets (cluster 3). SMARCC1 and SALL4 knockdown increased expression of the same 55-gene cluster (cluster 15), including genes involved in cholesterol synthesis and uptake. EP300 knockdown modestly decreased the cluster mean in all four datasets, although the seven cholesterol-homeostasis genes in that cluster showed little average change. Finally, some clusters, including those enriched for translation elongation (cluster 12) and mitochondrial RNA processing (cluster 19), were not strongly associated with any single regulator and may instead reflect weaker, less specific growth or stress responses shared across multiple perturbations.

Overall, after uniform processing with UniPerturb, the four datasets supported the same biological interpretation for the regulators with the strongest effects, despite differences in library preparation, cell numbers and sequencing coverage.

## Discussion

Single-cell CRISPR screening has become a core tool in functional genomics, yet data analysis remains split across vendor-specific alignment tools, custom laboratory scripts and separate statistical packages. Because barcode parsing, ambient-guide filtering, quality-control cutoffs and covariate adjustments are rarely standardized or recorded together, technical differences are difficult to separate from biology when studies are compared.

UniPerturb addresses this problem with three design choices. The first is standardized data and metadata: a samplesheet, SeqSpec files, a guide metadata table and a run configuration describe each experiment in machine-readable form, and a MuData object accumulates the counts, guide assignments and results as the analysis proceeds, so that each effect estimate can be traced back to the cells and guides that produced it. The second is a modular workflow: read quantification, quality control, guide assignment and inference run as separate stages, alternative methods can be used for guide assignment and inference, and Nextflow lets the same analysis run on local workstations, institutional Slurm clusters and cloud platforms. The third is the recipe: a tested combination of input specifications and analysis settings that adapts the workflow to one assay design without changes to the pipeline itself.

Existing tools address parts of this path. Vendor software such as 10x Cell Ranger quantifies reads for specific commercial chemistries, and nf-core/crisprseq (nf-co.re/crisprseq) analyzes pooled screens in which guide abundance is read out from bulk DNA. Pertpy provides a broad collection of downstream analyses that start from count matrices stored in AnnData or MuData objects (Heumos *et al*., 2026), and scPerturb offers a harmonized collection of published datasets (Peidli *et al*., 2024). UniPerturb complements these resources. It covers the steps from the sequencing reads of a new single-cell CRISPR screen to guide- and element-level effect tables, records the assay description and analysis settings along the way, and writes MuData files that downstream frameworks can read.

We validated recipes on public datasets that differ in perturbation modality, readout and biological question: CRISPRi enhancer mapping with a whole-transcriptome readout, targeted TAP-seq, essential-scale gene repression with dual guides and pooled base editing. In the base-editing screen, PerTurbo recovered the direction of all three published discoveries on the published cell set, although none reached the original 5% FDR threshold. In the high-MOI Gasperini screen, the reanalysis recovered 373 of 381 promoter controls and 419 of 470 high-confidence enhancer–gene links, and in the Schraivogel chromosome 8 TAP-seq screen PerTurbo recovered 20 of the 30 testable published links. In the Replogle essential-scale screen, matched perturbation profiles from the two analyses correlated far more strongly than mismatched ones (median 0.531 versus 0.012). Deposited data also supported new questions: extending the Gasperini analysis to *trans* effects identified an erythroid response to perturbation of a GATA1 enhancer that was reproduced by two independent guide pairs. These recipes give users a tested starting point for screens of each type.

The IGVF interlaboratory evaluation addressed a different question: whether results remain consistent when the same biological sample is profiled with different technologies in different laboratories. Four laboratories profiled aliquots from two WTC11 iPSC biological replicates carrying the same CRISPRi library. The four technologies comprised three 10x Genomics chemistries and CC-Perturb-seq. SeqSpec files handled the different read structures and the run configuration carried the settings suggested by each data producer, so one workflow processed all four datasets. The results agreed at each level of the analysis. At the guide level, the datasets recovered comparable numbers of cells per guide despite large differences in RNA and guide coverage. At the element level, 72–84% of intended targets were recovered at an empirical false discovery rate of 10% in every dataset. At the level of transcriptional programs, 4,252 element–gene pairs were shared by at least two datasets and 875 by all four (compared with 355 and fewer than one expected by chance), responses grouped by perturbed regulator and not by technology for 21 of 27 elements, and the expected targets of REST, HIF1A and the PRC2 members EZH2 and SUZ12 were enriched in all four datasets. The similar responses to knockdown of HIF1A and of its dimerization partner ARNT provided a check that did not depend on external data. CC-Perturb-seq, an open-source protocol, matched or exceeded the commercial kits in on-target recovery.

Our study has several limitations. The IGVF interlaboratory evaluation used one cell line and a library of 46 regulators, and each technology was run by a different laboratory. Therefore, it measures the consistency of uniformly processed data and does not rank technologies. No orthogonally validated *trans* targets were available for this library, so our assessment of *trans* effects relies on agreement between datasets, enrichment for known targets and internal controls, and this enrichment was clear only for the regulators with the strongest responses. Negative controls were not entirely silent: a few olfactory-receptor and non-targeting elements produced DEGs in individual datasets, which indicates that calibration of transcriptome-wide tests can still be improved. Perturbations that impair self-renewal, such as those of core pluripotency factors, were depleted before profiling, which limits what any analysis can recover for them. Guide assignment was not benchmarked against ground truth, and species-mixing experiments would be needed to measure misassignment rates at different levels of ambient guide RNA. Finally, UniPerturb currently supports RNA readouts and does not yet handle chromatin accessibility, surface-protein or spatial readouts, or single-cell genotyping to link base-editing guides to the edits they introduce.

By providing a transparent and portable path from raw reads to effect tables, UniPerturb supports variant-to-function studies and predictive modeling. Because most complex disease variants lie in noncoding regulatory DNA, where simply picking the nearest gene often misses the true target, standardized CRISPRi enhancer mapping and base-editing workflows can provide causal evidence linking GWAS loci to target genes. Just as importantly, the MuData files, SeqSpec records and effect tables produced by UniPerturb supply the consistently processed and documented datasets needed to build and test predictive perturbation models. As single-cell CRISPR screens expand across primary tissues, developmental systems and multimodal readouts, UniPerturb offers a shared framework for making results comparable across assays, technologies and laboratories.

## Methods

### Public dataset processing

For each study, we selected the deposited experiment corresponding to the assay evaluated in **Fig. 4**. A measurement set was the capture unit used to join RNA, guide and, where available, hashtag libraries by cell barcode. Sequencing lanes and repeat sequencing of a capture were grouped under the same measurement-set identifier. We used the full set of selected captures before applying the recipe-specific cell filters. For each comparison, we recorded the original expression and guide-assignment sources separately from the published significance reference.

#### Gasperini at-scale enhancer screen

Gasperini et al. (2019) profiled pilot and at-scale CRISPRi screens in K562 cells. The at-scale screen targeted 5,779 candidate enhancers of which 3,853 were selected by an epigenomic model, 948 systematically sampled exploratory DNase-hypersensitive sites and 978 sites carried forward from the pilot. We used the 32 at-scale measurement sets in the UniPerturb samplesheet. The deposited reference contained 207,324 cells. The RNA expression matrix is GSE120861_at_scale_screen.exprs.mtx.gz, with the accompanying cell and gene files. We used GSE120861_at_scale_screen.phenoData.txt.gz for the authors’ guide assignments and per-cell RNA and guide UMI totals. The UniPerturb reanalysis used previously quantified RNA counts and newly quantified guide reads.

Gasperini et al. reported 664 repressive enhancer–gene pairs within 1 Mb at 10% empirical FDR. The **Fig. 4a** reference used the 470 high-confidence pairs in **Supplementary Table S2B of Gasperini et al.**, which comprised 112 links recovered in both the pilot and at-scale screens and 358 supported by two independent guides at enhancers tested only in the at-scale screen. The 381 intended promoter–gene pairs formed a separate positive-control set, of which 369 passed the same threshold in the source study. We used GSE120861_all_deg_results.at_scale.txt.gz and the deposited gene–guide-group pairing table to identify tested reference-background pairs. In UniPerturb, we applied a 3,550 RNA UMI minimum and 10% mitochondrial RNA maximum, assigned guides with high-MOI SCEPTRE and estimated element-level cis effects with two-sided SCEPTRE. For the promoter precision–recall curve, we compared 380 tested intended pairs with 5,590 other tested promoter–gene pairs after excluding 102 with a published repressive effect at empirical FDR < 0.10. We ranked repressive SCEPTRE effects by increasing nominal P value and tied the remaining effects last. The e-GATA1 comparison used local PerTurbo for GATA1 and global PerTurbo for autosomal responses to two guide pairs at screen-wide q < 0.10.

#### Replogle K562 essential-scale screen

Replogle et al. (2022) reported separate K562 day-6 essential-scale and day-8 genome-scale CRISPRi screens. We independently quantified RNA and guide counts from the whole-transcriptome and direct guide-capture FASTQs for each of the 48 day-6 GEM groups listed in KD6_raw_files.csv. The full inference run resumed from a preprocessing checkpoint containing these counts and guide assignments. We identified the two guides in each construct from **Supplementary Table S1B of Replogle et al.** and used the paired guide identities as the unit of inference. The original dataset comprised 310,385 cells. The day-6 expression reference and the number of retained cells per construct came from K562_essential_normalized_bulk_01.h5ad, including its num_cells_filtered field, in Figshare+ record 20029387. We used a 1 Mb window for local tests and PerTurbo for global inference.

For Fig. 4b, we matched dual-guide constructs and response genes between the authors’ normalized day-6 pseudobulk profiles and the global PerTurbo log₂ fold changes estimated from the UniPerturb recount. For significance comparisons, we used the authors’ day-8 genome-scale Anderson–Darling differential-expression matrix with Benjamini–Hochberg adjustment (Figshare+ record 21632564, file 38349308). The on-target reference comprised 1,441 identity-matched pairs with an author-measured day-6 target and day-8 adjusted P < 0.05. A separate trans comparison restricted the reference to jointly tested construct–gene pairs on different nuclear chromosomes. Within that comparison, 875,098 of 11,152,518 pairs were significant in the authors’ day-8 results. Effect directions for the day-8 reference were obtained from K562_gwps_normalized_bulk_01.h5ad relative to the authors’ core controls. These significance comparisons span two K562 datasets sampled at different time points.

### Schraivogel chromosome 8 TAP-seq

Schraivogel et al. (2020) selected putative enhancers in defined regions of chromosomes 8 and 11 and measured transcripts from genes in the corresponding panels. We selected the chromosome 8 arm, which targeted 1,014 candidate enhancers and included 68 panel target genes. The 14 measurement sets, GSM4012694–GSM4012707, contained 112,260 cells in the deposited reference. We used the per-sample *.counts.csv.gz files for RNA counts and the matching *.pertStatus.csv.gz files for the authors’ binary guide-to-cell assignments. UniPerturb quantified its own RNA and guide counts from the selected samples and retained 91,407 cells for inference.

We matched the chromosome 8 enhancer–gene links in **Supplementary Table 3** of Schraivogel et al. to UniPerturb results by enhancer identity and target gene. For the local comparison, we compared the published calls with repressive SCEPTRE and PerTurbo calls at q < 0.05 among 3,913 pairs tested within 1 Mb. For the panel-wide comparison, we matched the authors’ chromosome 8 enhancer coordinates and target-panel genes to the PerTurbo results using Ensembl gene identifiers for the genes. We included pairs at least 1 kb from the target transcription start site, with no upper distance cutoff. The resulting 65,341 pairs included 30 published links. The remaining two involved DERL1 and ZHX1, which were absent from the inference matrix. We ranked repressive PerTurbo effects by increasing nominal P value and tied all other effects last. Recall was calculated over the 30 testable published links. Each analysis retained the q values from its original multiple-testing correction. We calculated Spearman correlation between published and PerTurbo log₂ fold changes across all 30 links.

#### Morris beeSTING-seq

Morris et al. (2023) selected 46 fine-mapped blood-trait variants in 42 regulatory elements for pooled base editing, with three guides per variant. We used the three base-editing measurement sets A–C. Each had separate cDNA, guide (GDO) and hashtag libraries, deposited as nine GEO sample records and sequenced across 48 runs. For Fig. 4d, we used the 12,068 cells in the first barcode set reported in **Supplementary Table S3J of Morris et al**. We re-quantified exonic RNA and assigned guides from corrected kallisto guide counts using the higher of the lane-specific cutoff and the published guide-specific cutoff (their Supplementary Table S3K).

We pooled guides according to the published variant–gene definitions (their Supplementary Tables S3L and S3M) and used PerTurbo to estimate cis effects for the 46 predefined pairs. We applied Benjamini–Hochberg correction across these 46 tests and compared the resulting log₂ fold changes with the published estimates. We also tested non-targeting controls against the same genes, yielding 555 control pairs shown in the volcano plot.

### WTC11 library design and cross-laboratory distribution

The full library preparation protocol is available at protocols.io. In summary, lentivirus expressing the sgRNA and BFP was generated in 293T-WT cells. The virus was used to infect two separately grown populations of WTC11 cells, biological replicates 1 and 2. Virus was added at multiple titers to 2 × 10⁶ cells per condition per replicate. Eight days later, the titer that reached the target MOI of 0.3 was sorted to collect 3 × 10⁶ BFP-positive cells per replicate, enriching for infected cells. Cells were expanded for 12 days, then dissociated to single cells and cryopreserved in Bambanker at 1.66 × 10⁶ (replicate 1) or 1.14 × 10⁶ (replicate 2) cells per vial.

### CC-Perturb-seq dataset

Cryopreserved TF Perturb-seq benchmarking WTC11 iPSCs representing two biological replicates were obtained from the Hon lab and rapidly thawed at 37 °C. Cells were diluted in pre-warmed mTeSR Plus, washed in PBS supplemented with RNase inhibitors, and processed using circular capture Perturb-seq ([CC-Perturb-seq](https://www.biorxiv.org/content/10.64898/2026.11.04.763740v1)). Cells were fixed in 1% formaldehyde for 10 min on ice, permeabilized with 0.2% Triton X-100 for 3 min, and treated with 2 mM bis(sulfosuccinimidyl)suberate (BS3) for 20 min on ice, with Tris quenching and a second Triton X-100 permeabilization. The two replicates were assigned to non-overlapping sets of wells across 48 Round 1 barcodes, preserving replicate identity through the sample-to-well map. Reverse transcription was performed using Maxima H Minus reverse transcriptase and well-specific barcoded poly(dT), random-hexamer and sgRNA-specific capture primers. Cells were then pooled and subjected to two additional rounds of ligation-based barcoding in 96-well plates before division into 8 separately indexed sub-libraries covering ∼200,000 cells.

Following cell lysis, biotinylated cDNA was captured on streptavidin beads, template-switched and amplified using KAPA HiFi HotStart ReadyMix. A 0.7× SPRI separation partitioned amplified material into a bead-bound gene-expression fraction and an sgRNA-enriched supernatant. Gene-expression libraries were prepared by fragmentation, end repair, A-tailing, adapter ligation and indexed PCR. The sgRNA fraction underwent feature-specific PCR, biotin-based strand selection and alkaline release of single-stranded DNA, followed by CircLigase-mediated circularization, DraI re-linearization and inverse PCR to generate indexed sgRNA libraries. Gene-expression and sgRNA libraries retained matching combinatorial cell barcodes and were assessed using Qubit dsDNA HS and Bioanalyzer.

#### 10x 5′ HT v2 and GEM-X v3 datasets

Two cryopreserved biological replicates of TF Perturb-seq benchmarking WTC11 iPSCs supplied by the Hon lab were thawed and washed in mTeSR Plus supplemented with approximately 1% bovine serum albumin and 10 µM ROCK inhibitor (Stem Cell Technologies Cat. No. 72304). Cells were resuspended in the same medium, counted using trypan blue and a Countess 3, and diluted to 1,500 live cells/µL. Each replicate was loaded into two lanes per chemistry (10x Genomics 5′ HT v2 and GEM-X v3), targeting recovery of 20,000 cells per lane. Single-cell libraries were generated using Chromium Next GEM Single Cell 5′ HT v2 (10x Genomics, GEM Kit part no. 1000377; Gel Bead Kit part no. 1000376; Chip N part no. 1000375) and Chromium GEM-X Single Cell 5′ v3 (GEM Kit part no. 1000701; Gel Bead Kit part no. 1000700; Chip Kit part no. 1000698). Following reverse transcription and cleanup, cDNA was amplified for 12 cycles and separated for gene-expression and sgRNA library preparation. Gene-expression libraries underwent fragmentation, adapter ligation and 10 cycles of sample-index PCR (10x Genomics, part nos. 1000190 and 1000694, respectively); sgRNA libraries were prepared using the corresponding 5′ CRISPR or Feature Barcode reagents (10x Genomics, part nos. 1000451 and 1000703, respectively), with 10 cycles each of feature and sample-index PCR. Libraries were assessed by Qubit dsDNA HS and TapeStation. Four gene-expression libraries and their matched sgRNA libraries were pooled at 4:1 for shallow sequencing on a NextSeq using a P2 100-cycle kit; all 16 libraries were subsequently pooled and submitted for NovaSeq sequencing.

#### 10x 5′ HT v2 (HTO) dataset

Cryopreserved WTC11 iPSCs were thawed and washed once with 10 ml staining buffer (1% BSA in 50% PBS, 50% culture medium). Then 10 × 10⁶ harvested cells were resuspended in 1 ml staining buffer in a 1.5 ml tube. Aliquots of 50 µl of the cell suspension were transferred to 12 wells of a PCR strip, each containing 1 µl (0.5 µg) of TotalSeq-C anti-human hashtag antibody 1 to 12 (BioLegend), and kept at 4 °C with rotation for 20 min. All cells were then pooled and washed three times, with 10 ml ice-cold staining buffer, 10 ml staining buffer and 10 ml PBS with 1% BSA. The cells were resuspended in PBS with 1% BSA and filtered through a 30 µm pre-separation filter (Miltenyi Biotec). Transcriptome, sgRNA and HTO libraries were prepared according to the 10x Genomics CG000513 protocol with two modifications: 173,000 cells were super-loaded at step 1.2 (Load Chromium Next GEM Chip N), and four times the input sgRNA cDNA recommended by the protocol was used for the sgRNA libraries. The full protocol is available at protocols.io. The LentiGuide-10X-CS1-3’-BFP-puro vector was constructed by Gibson assembly of an mTagBFP2-P2A-puro coding fragment with a vector PCR fragment of LentiGuide-10X-CS1-3’-puro (Huangfu laboratory), omitting the puromycin sequence.

#### 10x 3′ v3.1 dataset

Cryopreserved TF Perturb-seq benchmarking WTC11 iPSC cells were obtained from the Hon lab and rapidly thawed in a 37 °C water bath, pelleted, and washed 2 times with PBS supplemented with 2% FBS and 5 mM EDTA (1 mL per sample). Cells were resuspended in PBS containing 2% FBS and 5 mM EDTA (200 μL per 1–1.5 × 10⁶ cells) and stained with LIVE/DEAD™ Violet Viability/Vitality Kit (L34958; Invitrogen) at a 1:1000 dilution for 10 min on ice. After staining, cells were resuspended in PBS with 2% FBS and 5 mM EDTA (500 μL per 1–1.5 × 10⁶ cells).

Live single cells were isolated by fluorescence-activated cell sorting using a BD FACSymphony™ S6 Cell Sorter (BD Biosciences), followed by one wash with PBS supplemented with 0.04% BSA (1 mL per sample). Single-cell gene-expression and sgRNA capture libraries were generated using the Chromium Next GEM Single Cell 3′ HT Reagent Kit v3.1 with Feature Barcode technology for CRISPR Screening (Dual Index; 10x Genomics), following user guide CG000418. We prepared two biological replicates. For each replicate, approximately 110,000 cells were loaded, split across two Chromium chip lanes. GEMs were generated using the Chromium Next GEM Single Cell 3′ HT GEM Kit v3.1 (PN-1000373), Gel Bead Kit v3.1 (PN-1000372) and Chromium Next GEM Chip M (PN-1000371). Following reverse transcription and cleanup, cDNA was amplified for 11 cycles and the product split for gene-expression and sgRNA library construction. Gene-expression libraries were prepared with the Library Construction Kit (PN-1000190) through fragmentation, end repair, A-tailing, adaptor ligation and 7 cycles of sample-index PCR. sgRNA capture libraries were constructed from the supernatant fraction using the 3′ Feature Barcode Kit (PN-1000262) with 10 cycles of sample-index PCR. All libraries were dual-indexed using the Dual Index Kit TT Set A (PN-1000215). Libraries were sequenced on an Illumina NovaSeq X platform (Illumina). Each 3′ gene expression library was sequenced to reach ∼20,000 read pairs per cell, and each CRISPR screening library for sgRNA capture was sequenced ∼50–60 × 10⁶ reads.

### WTC11 technologies analysis

The primary benchmark compared four datasets generated from a shared WTC11 iPSC background and CRISPRi guide library. The datasets were Hon Chromium 5′ HT v2 with hashtag oligonucleotides, Huangfu Chromium 3′ v3.1, Engreitz circular-capture Perturb-seq and Gersbach Chromium GEM-X v3. We used each assay’s read specification and retained the measurement-set labels. UniPerturb quantified RNA and guide counts, applied the configured cell and gene filters, and used the resulting binary guide assignments for inference. For the hashed dataset, hashtag demultiplexing informed singlet selection.

The main comparison used the full retained datasets and the high-MOI analysis settings. We compared cell retention, RNA depth, guide recovery and intended-target repression. For precision–recall, the reference positives were perturbations paired with their intended target genes. The negatives were tested pairs from non-targeting and olfactory-receptor controls after removing olfactory-receptor perturbations with excess calls in multiple datasets. Sensitivity analyses used high-MOI runs matched for cell number and RNA depth (**Supplementary Fig. S1**), cells assigned a single guide (**Supplementary Fig. S2**) and Benjamini–Hochberg thresholds (**Supplementary Fig. S3**).

For the primary PerTurbo comparison, we estimated empirical false discovery rates separately by dataset and by guide or element resolution. At each nominal P-value cutoff, we multiplied the fraction of negative-control pairs called by the number of tests in the screen-wide family and divided the result by the number of calls in that family. We monotonized these estimates across cutoffs and used empirical q < 0.10 for the primary comparison.

For global expression responses, we matched perturbation elements and response genes across datasets, compared signed log₂ fold changes and counted each gene called at empirical FDR < 0.1 in the same direction for a given element in at least two, at least three, or all four datasets. A gene could contribute to more than one element. For the chance comparison, we assumed independent calls across datasets while retaining each element’s up- and downregulated call counts and accounting for which genes were tested in each dataset. To evaluate agreement with external evidence, we compared responsive genes with CollecTRI regulons (Müller-Dott *et al*., 2023) and with ChIP–seq target sets as described below.

### ChIP–seq target enrichment

For Fig. 6a, we obtained human CollecTRI regulons (Müller-Dott *et al*., 2023) from OmniPath and included each transcription factor’s target genes regardless of the sign of the regulatory interaction. For each regulator with ENCODE ChIP–seq data in H1 or WTC11 cells, we assigned genes to its target set when an IDR-thresholded peak lay within 10 kb of the transcription start site in at least half of the available experiments. We used the GENCODE v46 MANE Select transcription start site when available, followed by the Ensembl canonical transcript and then the annotated gene start on the transcribed strand. For HIF1A, we used the published MCF-7 ChIP–seq gene set in ChEA 2022 (PMID 21447827). Within each dataset, we used a one-sided hypergeometric test to assess overlap between a target set and the genes called as DEGs at empirical FDR < 0.1 after each perturbation, combining upregulated and downregulated calls. The background comprised the genes tested in that dataset. We compared each regulator’s own enrichment with that under other regulators and control elements and applied a Bonferroni threshold across all element–target-set tests for each resource within a dataset. **Figure 6a,b** shows the six elements with the highest median enrichment across datasets for each resource.

### Clustering and enrichment of transcriptional responses

We selected the 27 regulator-targeting elements with a mean of at least 20 differentially expressed genes (DEGs) per dataset at empirical *q* < 0.1. Among genes tested in all four datasets, we selected the 2,000 most frequently called as DEGs across the 108 element–dataset combinations. We hierarchically clustered the rows (element–dataset profiles) and columns (genes) of the PerTurbo log₂ fold-change matrix using average linkage and a distance of 1 − Pearson’s *r* (**Fig. 6d**). We applied optimal leaf ordering to the rows and recorded, for each element, the longest run of consecutive profiles from that element (**Fig. 6e**). We cut the gene dendrogram at a distance of 0.6 and retained branches containing at least 20 genes, yielding 20 clusters comprising 1,413 genes. For each element, we averaged log₂ fold changes across the genes in each cluster within each dataset, then averaged the four dataset means (**Fig. 6f**). Dots indicate responses for which all four dataset means had the same sign and the absolute value of their mean was at least 0.1. To annotate the clusters, we used five Enrichr gene-set libraries: MSigDB Hallmark 2020, GO Biological Process 2023, Reactome Pathways 2024, ChEA 2022 and ENCODE TF ChIP–seq 2015. The enrichment background comprised all 2,000 genes in **Fig. 6d**, including the 587 outside the retained clusters. We tested gene sets represented by at least five genes in this background using a one-sided hypergeometric test and applied Benjamini–Hochberg correction separately within each cluster and library. For annotation, we used *q* < 0.05 for pathway terms and *q* < 0.01 for transcription factor binding sets (**Supplementary Table S2**). For cluster 15, we identified the seven genes shared with the [Hallmark Cholesterol Homeostasis](https://www.gsea-msigdb.org/gsea/msigdb/cards/HALLMARK_CHOLESTEROL_HOMEOSTASIS) gene set in the Enrichr MSigDB Hallmark 2020 library (*ALCAM*, *HMGCR*, *LDLR*, *PNRC1*, *SC5D*, *SQLE* and *SREBF2*, Supplementary Table S2). For each perturbation, we averaged their log₂ fold changes within each dataset and then across the four datasets.

## Data availability

### Public screen accessions

Gasperini et al., K562 at-scale enhancer screen. GEO GSE120861.

Replogle et al., K562 Perturb-seq. Raw reads are in SRA BioProject PRJNA831566. The day-6 essential-scale and day-8 genome-scale datasets are BioSamples SAMN28561243 and SAMN28561242, respectively. The authors’ processed matrices are in Figshare+ record 20029387. The raw-file manifest is in Figshare+ record 20022944, and the published differential-expression results are in Figshare+ record 21632564.

Schraivogel et al., chromosome 8 TAP-seq. GEO GSE135497, samples GSM4012694–GSM4012707.

Morris et al., beeSTING-seq. GEO GSE171452, samples GSM7108133–GSM7108141, and SRA BioProject PRJNA719672.

### IGVF WTC11 benchmark accessions

The IGVF Data Portal indexes the primary WTC11 datasets under the following Analysis Set accessions. Hon, Chromium 5′ HT v2 with hashtag oligonucleotides. IGVFDS4761PYUO.

Huangfu, Chromium 3′ v3.1. IGVFDS8556LYRW.

Engreitz, circular-capture Perturb-seq. IGVFDS5057HJKP.

Gersbach, Chromium GEM-X v3. IGVFDS6673ZFFG.

The associated Gersbach Chromium 5′ HT v2 dataset is indexed under IGVFDS6237URFJ.

### External binding data

ENCODE H1 ChIP–seq peak files were ENCFF414CAB (EZH2), ENCFF779CWH and ENCFF738LQB (REST), ENCFF233GVJ and ENCFF225AMM (SUZ12), ENCFF435DTC (NANOG), ENCFF583FUX and ENCFF244VKF (EP300), ENCFF049SMR and ENCFF270GMO (MYC), ENCFF383EYO (POU5F1), and ENCFF959HJP (TCF12). The HIF1A MCF-7 target set was obtained from ChEA 2022 (PMID 21447827). ENCODE WTC11 ChIP–seq peak files were ENCFF580MYL (SMAD3), ENCFF126SGU (SMAD4), ENCFF032CCV (TCF7), ENCFF614IHQ (HMGA2) and ENCFF835WQS (AFF4).

## Code availability

UniPerturb source code, workflow documentation and example configurations are available at github.com/pinellolab/CRISPR_Pipeline. The benchmark project repository, github.com/IGVF/tf_perturb_seq, documents the WTC11 dataset identifiers and benchmark setup.

## Acknowledgments

We thank the Impact of Genomic Variation on Function (IGVF) Consortium for enabling this study and the development of this software. We are grateful to the IGVF CRISPR Focus Group, the Characterization Centers and the Working Groups for their valuable feedback.

## Author Contributions

L.F.d.S., L.B., A.B., O.P., E.J., I.W., B.B. and E.K. developed the computational pipeline. B.L., T.C.N., L.W., H.Z., C.Y.P., S.S.Y., D.H., N.Z., J.Z., N.H., C.A.G., G.H. and J.M.E. designed and executed the benchmark Perturb-seq experiments. T.C.N. collected CC-Perturb-seq data. O.P., T.B., T.C., A.S.B. and E.K. created tools and wrapped them as pipeline modules. L.F.d.S., L.B., A.B., M.N., I.W., A.K., S.G., Y.A.M., R.R., W.Q., G.Y., S.R., T.C., D.E.B., R.S., G.L., S.S.Y., B.H., E.K., D.H., C.A.G., G.H., J.M.E. and L.P. performed pipeline testing and benchmarking. L.F.d.S., L.B., A.B., O.P., M.N., E.J., I.W., E.C., R.R., A.R.G., B.H., E.K., C.A.G., G.H., J.M.E. and L.P. developed data formats and metadata schemas. L.F.d.S., L.B., A.B., O.P., M.N., E.J., R.R., B.L., A.S.B., E.K., C.A.G., G.H., J.M.E. and L.P. wrote the original manuscript draft. L.F.d.S., L.B., D.H., C.A.G., G.H., J.M.E. and L.P. conceived and designed the study. L.F.d.S. and L.B. performed formal data analysis. L.F.d.S., L.B. and O.P. generated figures and visualizations. L.P. supervised the work. All authors read and approved the final manuscript.

## Supplementary Figures and Legends

**Supplementary Figure S1.**
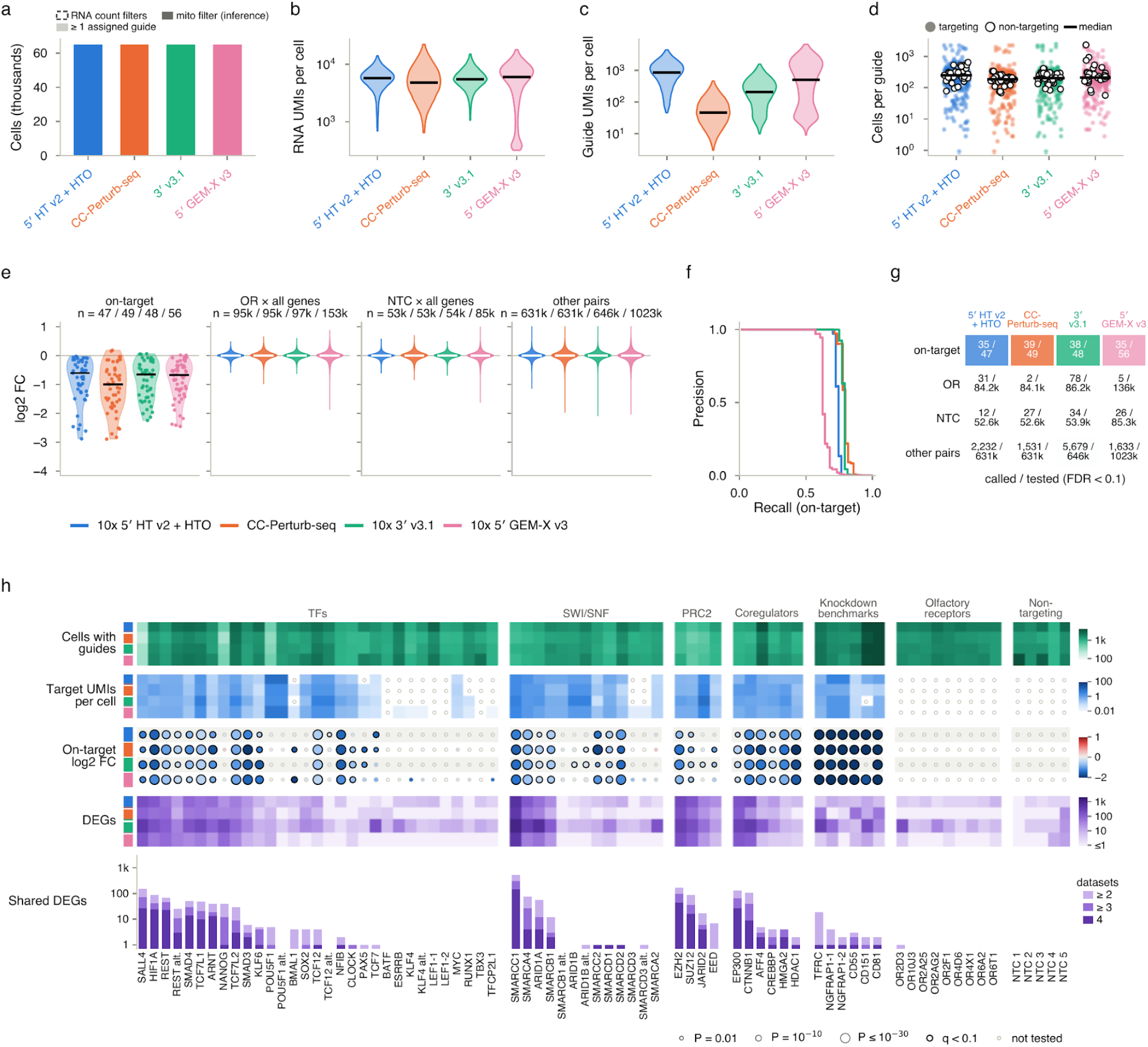
Recovery of intended targets after down-sampling to matched cell numbers and RNA depth. **a–d**, Cell and guide recovery after down-sampling the four WTC11 datasets to matched numbers of cells and RNA UMIs per cell. Panel a shows cells passing RNA count filters (dashed outline), cells with at least one assigned guide (light fill) and cells passing the mitochondrial filter and retained for inference (dark fill). Panels b and c show RNA and guide UMIs per cell, respectively. Panel d shows cells per guide for targeting (filled) and non-targeting (open) guides. Horizontal lines indicate medians. **e**, Distributions of log₂ fold changes for tested element–gene pairs, as in Fig. 5f. On-target pairs combine regulators and knockdown benchmarks. Counts are given in dataset order. **f, g**, Precision and recall of intended-target pairs against OR and NTC pairs, ranked by P value (f), and pairs called at FDR < 0.1 out of pairs tested (g), as in Fig. 5g,h. OR elements with excess calls in multiple datasets were excluded from the OR controls. **h**, Element-level summary as in Fig. 5i.

**Supplementary Figure S2.**
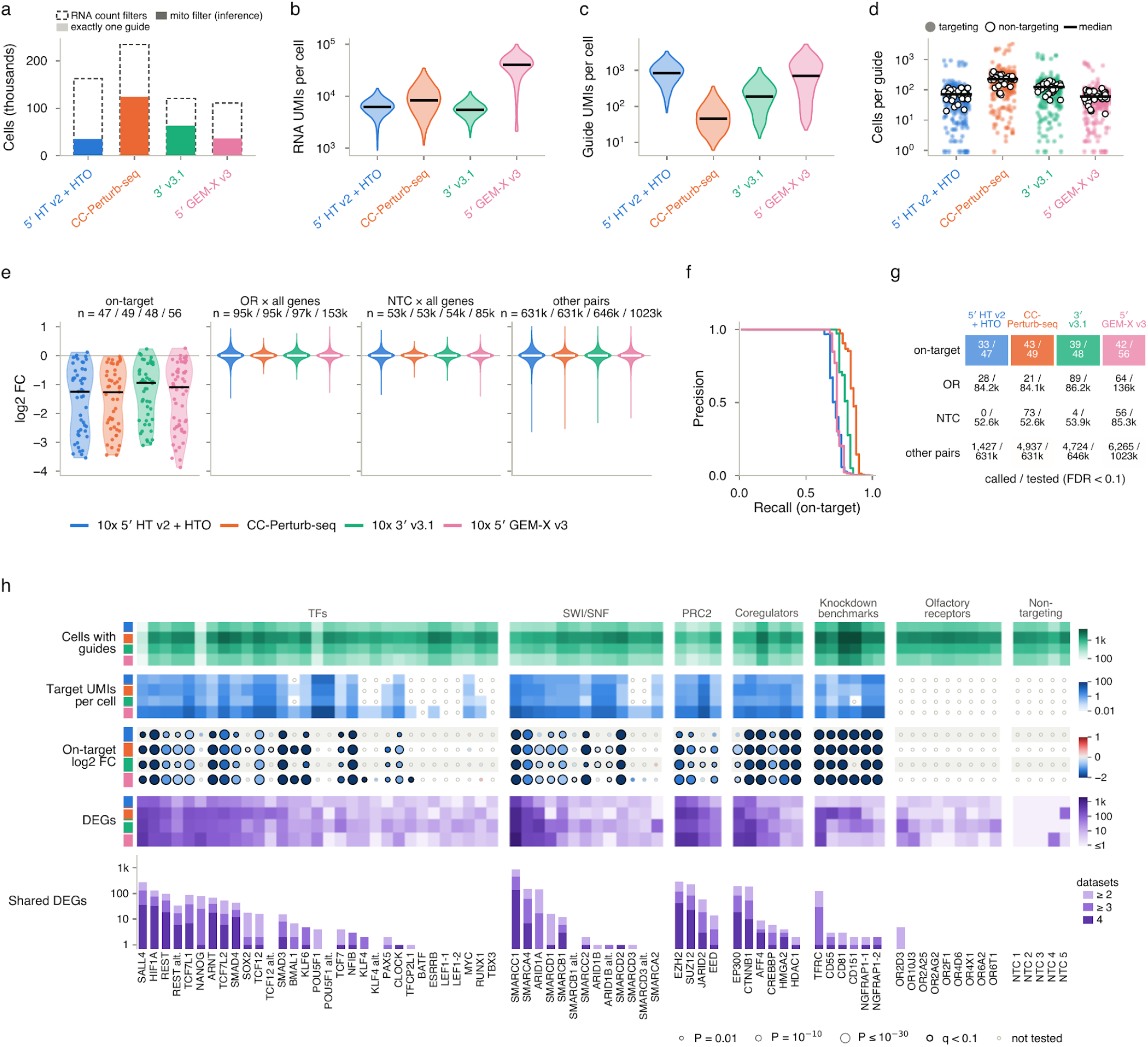
Recovery of intended targets in cells with a single assigned guide. **a–h**, Panels as in Fig. 5b–i, restricted to cells with exactly one assigned guide. In a, the light fill indicates cells with exactly one assigned guide. In e, on-target pairs combine regulators and knockdown benchmarks. In f and g, OR elements with excess calls in multiple datasets were excluded from the OR controls.

**Supplementary Figure S3.**
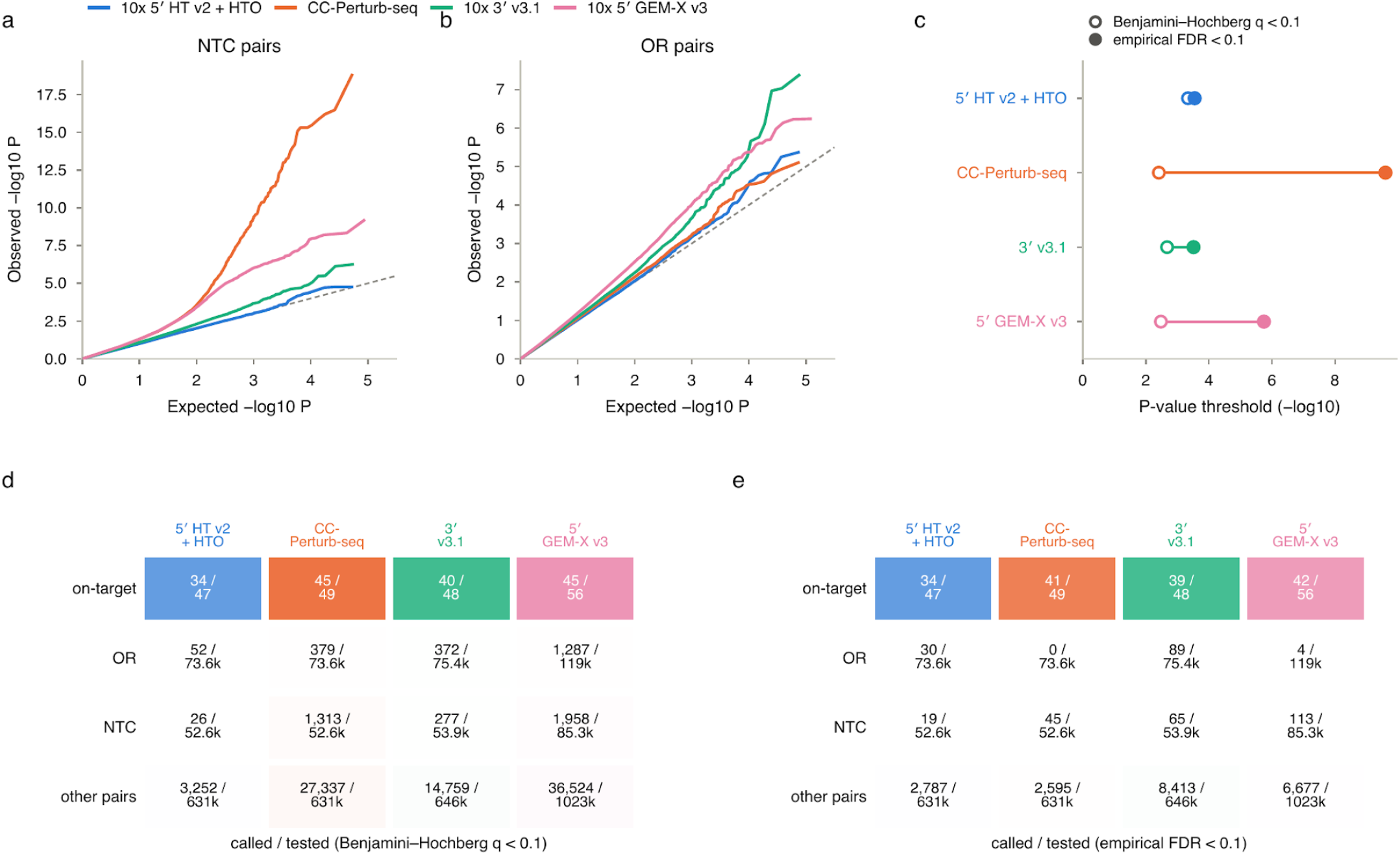
Calibration of control P values and comparison of significance thresholds. **a, b**, Observed versus expected −log₁₀ P values for NTC pairs (a) and OR pairs (b) in each dataset. Dashed lines indicate the expectation under the null. **c**, Nominal P-value thresholds corresponding to Benjamini–Hochberg q < 0.1 (open circles) and empirical FDR < 0.1 (filled circles) in each dataset. **d, e**, Pairs called out of pairs tested at Benjamini–Hochberg q < 0.1 (d) and at empirical FDR < 0.1 (e). Panel e matches Fig. 5h. OR2D3 and OR2F1 were excluded from the OR controls in d and e.

**Supplementary Figure S4.**
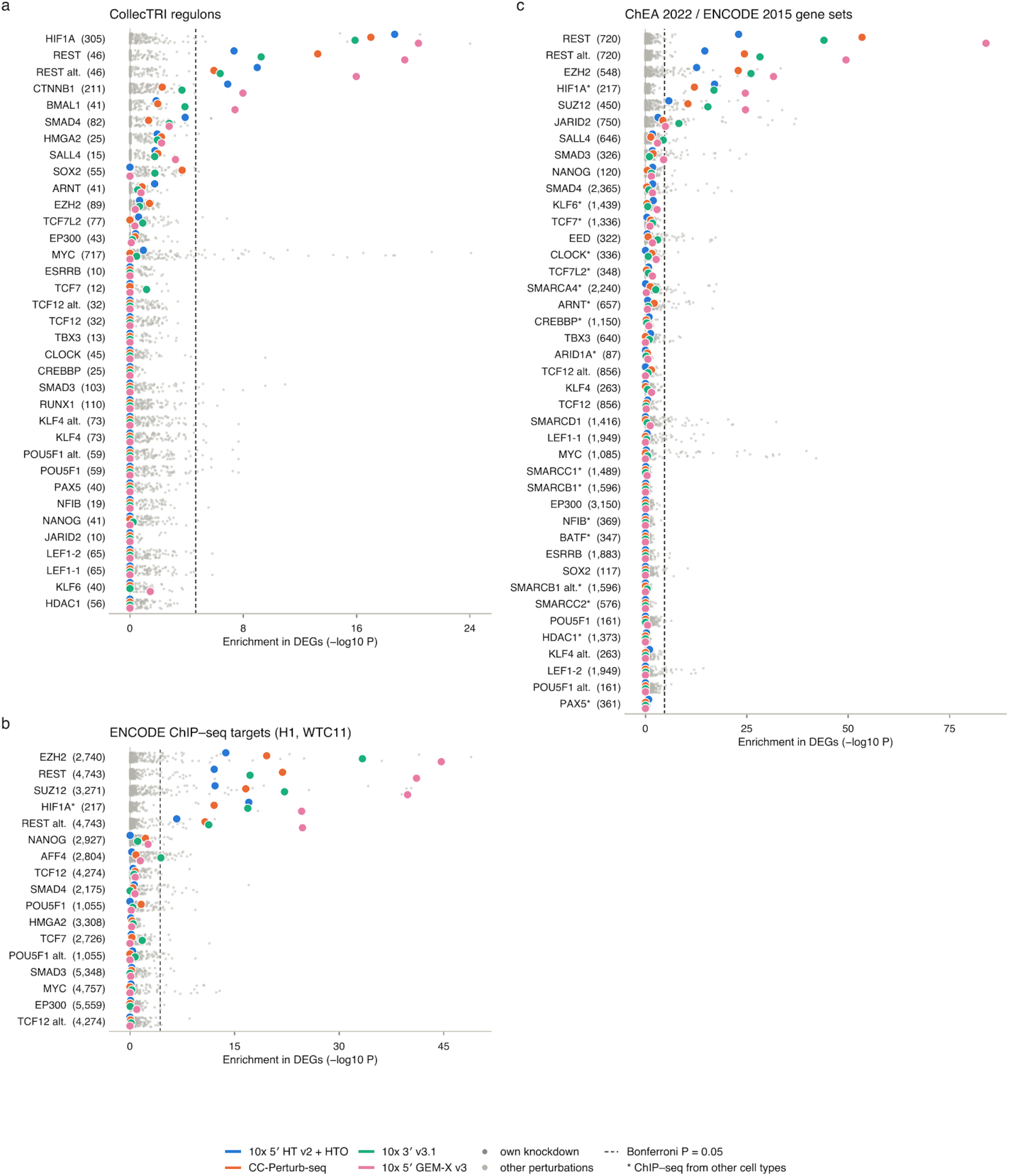
Enrichment of known regulatory targets for all tested regulators. **a–c**, Enrichment among DEGs of CollecTRI regulons (a), ENCODE ChIP–seq targets in H1 or WTC11 cells (b) and ChEA 2022 or ENCODE TF ChIP–seq 2015 gene sets (c), displayed as in Fig. 6a,b for every perturbation element with a target set in the resource. Numbers in parentheses give the size of each target set. Colored points show enrichment of each regulator’s target set after knockdown of its corresponding element, one point per dataset. Gray points show the same target set under other perturbations. Dashed lines mark the Bonferroni threshold (family-wise P = 0.05). Asterisks mark ChIP–seq data from other cell types.

**Supplementary Figure S5.**
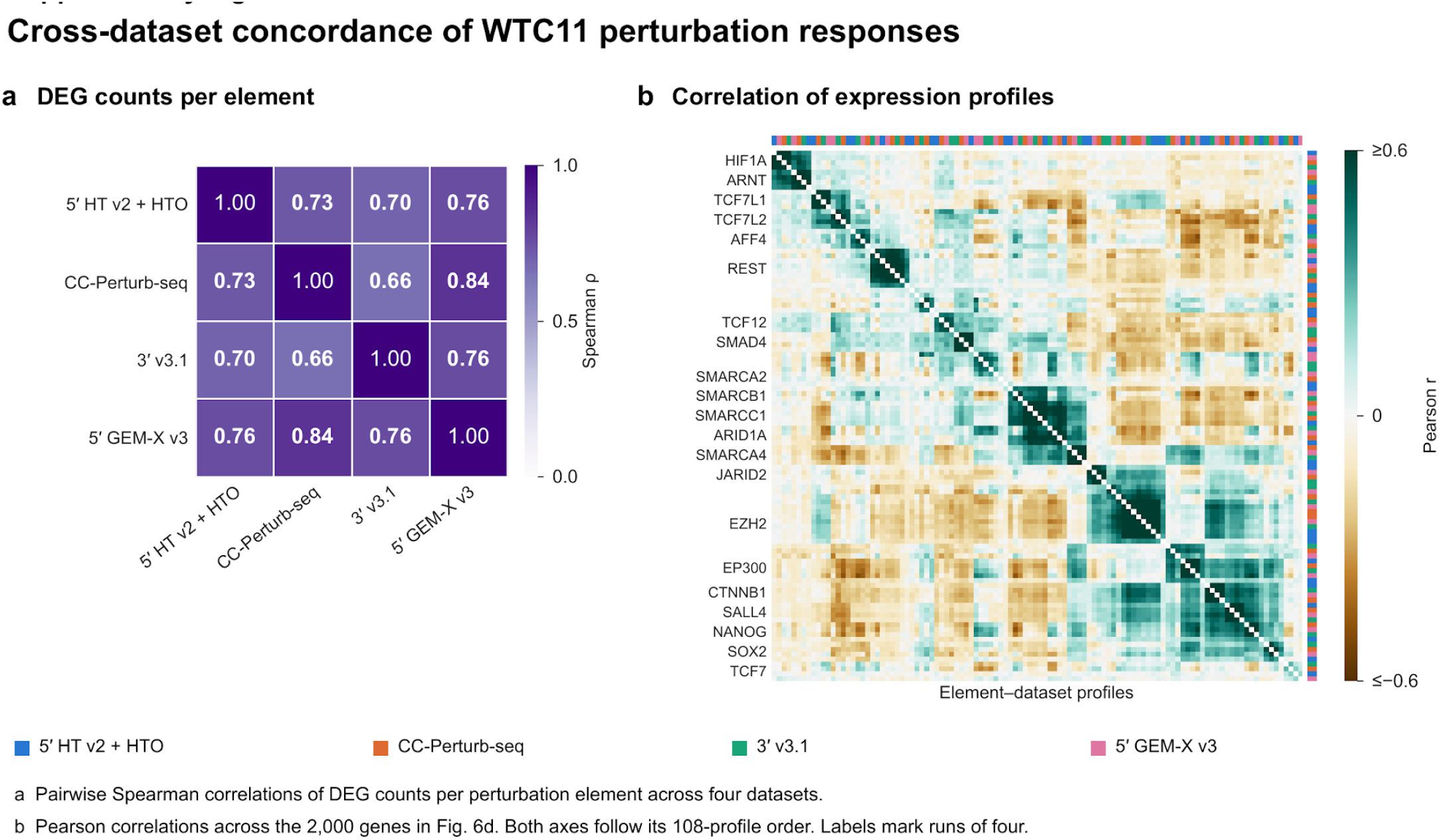
Cross-dataset concordance of WTC11 perturbation responses. **a**, Pairwise Spearman correlations of DEG counts per perturbation element across the four datasets. **b**, Pearson correlations between the 108 element–dataset profiles across the 2,000 genes in Fig. 6d. Both axes follow the profile order in Fig. 6d. Labels mark runs of four adjacent profiles for the same element.

